# A large-scale paired comparison of signal-space projection and GEDAI for resting-state MEG denoising

**DOI:** 10.64898/2026.12.24.776657

**Authors:** Gian Marco Duma, Anna-Lisa Schuler, Patrick Miao, Paolo Bonanni, Zhengchen Cai, Giovanni Pellegrino

## Abstract

Artifact removal is a routine step in resting-state magnetoencephalography (MEG). Most established methods, including signal-space projection (SSP), depend on auxiliary electrocardiogram (ECG) and electrooculogram (EOG) channels, on the detection of cardiac and ocular events, or on operator decisions. The recently introduced Generalized Eigenvalue De-Artifacting Instrument (GEDAI) needs none of these, but it has been validated only on EEG. If it performed as well as SSP in MEG, it would make routine cleaning simpler. To test this, we cleaned 821 resting-state recordings from 377 healthy participants of the Open MEG Archive (OMEGA) with both methods and compared them with the uncleaned data, first on artifact suppression and signal preservation and then, in source space, on brain fingerprinting of regional spectra and beta-band connectivity. SSP suppressed cardiac and blink activity more than GEDAI, but it also altered the data more, removing 52.8% of the signal energy against 23.5% and attenuating posterior alpha, which GEDAI left nearly unchanged. Despite these differences, regional spectra identified recordings equally well after both methods (77.4% and 78.6%; uncleaned 64.0%). With orthogonalized beta-band connectivity, however, identification was markedly higher after GEDAI (88.5% versus 54.9%), a difference that disappeared in a post hoc analysis without orthogonalization. Repeating the fingerprinting comparison in an independent dataset (WAND, 164 participants) reproduced this pattern. Although no ground truth is available, these results indicate that GEDAI, which needs neither auxiliary channels nor operator input, preserves more of the signal and performs as well as SSP on spectral fingerprinting and better on orthogonalized connectivity fingerprinting.

## 1 Introduction

### 1.1 Resting-state MEG and the impact of data processing

Magnetoencephalography (MEG) measures the magnetic fields generated by synchronized neuronal currents non-invasively and with millisecond resolution, and with individual head models it can localize their cortical generators (Arcara et al., 2024; Gross et al., 2013; Hedrich et al., 2017). Resting-state recordings yield individual markers of brain function, from regional spectral power to large-scale connectivity, distinctive enough to identify a person from a brief recording (da Silva Castanheira et al., 2021; Troisi Lopez et al., 2025). These markers have been validated against intracerebral recordings, for both resting oscillations (Afnan et al., 2023) and amplitude-based connectivity (Afnan et al., 2025). MEG applications range from the presurgical localization of the epileptogenic zone (Pellegrino et al., 2016, 2018b, 2020a) and markers of outcome after stroke (Pellegrino et al., 2019a) to studies of how cortical connectivity and excitability respond to the environment (Pellegrino et al., 2022; Schuler et al., 2023).

These results depend directly on data processing decisions. The source imaging method, the forward model and the extraction of regional time series all shape the final estimate (Brkić et al., 2023; Hedrich et al., 2017; Pellegrino et al., 2016, 2018b, 2020a), and analytical flexibility, including the choice of cleaning pipeline, can substantially change results (Bertazzoli et al., 2021; Cesnaite et al., 2026; Trübutschek et al., 2024). Separating brain activity from artifacts is a fundamental step in the analysis, because cardiac, ocular, muscle and environmental artifacts often overlap with brain activity in space and frequency (Gross et al., 2013; Muthukumaraswamy, 2013). Yet artifact cleaning is arguably the least standardized step, and different analysts make different choices on the same data (Cesnaite et al., 2026; Trübutschek et al., 2024).

The most widely used corrections are signal-space projection (SSP; Uusitalo & Ilmoniemi, 1997) and independent component analysis (ICA; Jung et al., 2000; Vigário et al., 2000). Both depend on operator decisions about which events to detect, which components to remove and over which frequencies, often made by visual inspection, which reduces reproducibility. Inappropriate choices also degrade the output: in frontal lobe epilepsy, a simplified ICA procedure reduced the accuracy and increased the spatial spread of MEG source imaging of interictal spikes (Pellegrino et al., 2020b). Automated component classifiers such as ICLabel reduce manual review (Pion-Tonachini et al., 2019), but they still depend on a prior decomposition and on classification thresholds and were developed mainly for EEG; moreover, more aggressive cleaning is not necessarily better (Delorme, 2023).

A recently developed method, the Generalized Eigenvalue De-Artifacting Instrument (GEDAI; Ros et al., 2025), offers the potential for a more standardized processing pipeline that reduces inter-operator variability. Based on generalized eigendecomposition denoising (Cohen, 2022; de Cheveigné & Simon, 2008), GEDAI contrasts the data covariance with a reference covariance derived from a forward-model lead field and, within wavelet frequency bands, removes components that are least compatible with brain sources using an automatically selected threshold (SENSAI). It needs no ECG or EOG channels, event detection or manual selection, and in MEG, where individual head models are routinely computed for source imaging (Pellegrino et al., 2016, 2020a), it can use a subject-specific lead field. GEDAI has, however, been validated only on EEG (Hajhassani et al., 2026; Ros et al., 2025). It is now available for MEG in Brainstorm and Python (Ros et al., 2026), but to our knowledge it has not yet been evaluated on MEG data.

The aim of the present work is to test, for the first time in MEG, whether a method that is simpler for the user, needing no auxiliary channels or operator decisions, performs comparably to a more established pre-processing pipeline. This requires comparing the output of GEDAI with that of another pipeline on a task whose performance is already known. For this purpose, we selected MEG brain fingerprinting (da Silva Castanheira et al., 2021) as the benchmark.

The pipeline used for MEG brain fingerprinting in the Open MEG Archive (OMEGA) provides a well-established SSP procedure, with event-based projectors for cardiac and ocular artifacts and projectors for low-frequency (1–7 Hz) and high-frequency (40–400 Hz) contamination, all implemented in Brainstorm (da Silva Castanheira et al., 2021; Tadel et al., 2011). SSP was also used for cardiac and ocular artifacts in our validation of MEG source imaging against intracerebral recordings (Afnan et al., 2023). SSP is effective and reproducible, but it requires ECG and EOG channels, reliable event detection in those channels and fixed frequency bands, and each projector also removes brain activity with a similar field pattern (Haumann et al., 2016; Uusitalo & Ilmoniemi, 1997).

We selected these two methods because they are available in open-source software (e.g., Brainstorm) and scalable to hundreds of recordings, yet they define the artifact subspace in fundamentally different ways: from detected events and frequency bands, or from a forward-model reference. Other approaches address different problems: signal-space separation and its temporal extension reject external and nearby interference in MEGIN (Elekta) systems (Taulu & Kajola, 2005; Taulu & Simola, 2006; Helle et al., 2021), and artifact subspace reconstruction targets transient bursts, mainly in EEG (Mullen et al., 2015). ICA was not included because, in MEG, it still requires components to be selected by an operator or a classifier. Head-to-head MEG comparisons of cleaning methods have so far used evoked responses in small samples (Gonzalez-Moreno et al., 2014; Haumann et al., 2016).

We compared the two methods on identical preprocessed recordings from 377 healthy participants in OMEGA (821 resting-state acquisitions; Niso et al., 2016). Because the true neural signal is unknown, we first quantified what each method removes relative to the uncleaned data: (a) spectral change, (b) suppression of cardiac and blink activity, (c) overall signal modification and (d) change in posterior alpha. These measures cannot show whether downstream estimates remain meaningful. We therefore added (e) a downstream benchmark that needs no ground truth: MEG fingerprinting of regional power spectra and beta-band amplitude envelope connectivity (da Silva Castanheira et al., 2021), with the uncleaned data as a reference. Finally, we repeated the fingerprinting comparison of SSP and GEDAI in an independent cohort, the Welsh Advanced Neuroimaging Database (WAND; McNabb et al., 2025), to test whether the results generalized beyond OMEGA. Fingerprinting builds on the well-replicated observation that neurophysiological profiles are stable within individuals and distinct between them (da Silva Castanheira et al., 2021, 2024; Sareen et al., 2021), making individual identifiability a useful, albeit indirect, indicator of the preservation of meaningful brain signals. Rather than assuming that one method is universally preferable, our aim was to provide a systematic, large-scale comparison of two automatable MEG artifact-removal strategies, assessing not only their effects on signal characteristics and artifact suppression but also their implications for the preservation of individual neural fingerprints. By examining these complementary dimensions, we sought to characterize the respective strengths and limitations of each approach and provide empirical guidance for selecting artifact-removal strategies in large-scale and routine MEG analyses.

## 2 Methods

### 2.1 Data, ethics and participants

We analysed resting-state recordings of healthy participants from the Open MEG Archive (OMEGA, release 3.1.1; Niso et al., 2016), acquired on the 275-channel CTF MEG system of the Montreal Neurological Institute. OMEGA data collection was approved by the McGill University Health Centre Research Ethics Board (Protocol 2014-288, NEU-13-031), and data were accessed under the OMEGA Data Usage Agreement. Western University ethics approval for this secondary analysis ID 123729. The independent validation cohort was drawn from the Welsh Advanced Neuroimaging Database (WAND; McNabb et al., 2025), whose data collection was approved by the Cardiff University School of Psychology Research Ethics Committee (EC.18.08.14.5332RA3); all participants gave written informed consent, including permission for their anonymised data to be shared publicly. Of the 444 OMEGA healthy participants, 392 had an individual MRI, and 15 of these were excluded for technical reasons (missing MEG files, 9; severe MRI–MEG coregistration errors, 4; other import problems, 2). The final cohort comprised 377 participants with 821 recordings from 469 sessions, labelled as baseline rest (659), rest after another task (143) or rest after sleep (19).

Table 1 summarizes the cohort. Participants contributed a median of 2 recordings (range 1–8); 265 participants contributed more than one. Median recording duration was 5 min (total 70.7 h).

**Table 1.** Cohort characteristics (377 participants, 821 acquisitions). Characteristic Value

| **Characteristic** | **Value** |
|---|---|
| Participants / acquisitions / sessions | 377 / 821 / 469 |
| Sex, female / male | 229 (60.7%) / 148 (39.3%) |
| Age at first retained session, years | 41.76 ± 20.77; median 30.00 (IQR 23.61–64.76); range 18.19–83.78 |
| Handedness, right / left / ambidextrous / unknown | 336 / 25 / 3 / 13 |
| Task label, acquisitions (participants) | rest 659 (376); restaftertask 143 (80); restaftersleep 19 (19) |
| Acquisitions per participant | 2.18 ± 1.21; median 2; range 1–8 |
| Participants with > 1 acquisition | 265 |
| Sessions per participant | mean 1.24; median 1; range 1–5; 67 with > 1 session |
| Recording duration, min | 5.17 ± 1.40; median 5 (IQR 5–5); range 0.33–10 |
| Total recording time, h | 70.73 |
| MEG system / native sampling rate | CTF 275-channel / 2400 Hz |

Values are n (%), mean ± SD, median (IQR) and range. Task-label participant counts overlap because participants could contribute recordings with more than one label.

**Table 2.** Processing steps of the two branches, applied independently to the same uncleaned data.

| **Step** | **SSP branch** | **GEDAI branch** |
|---|---|---|
| Input | Common preprocessing (CTF compensation, notch 60–540 Hz, 0.3 Hz high-pass, 512 Hz) | Same common preprocessing, no active SSP |
| Channels | MEG channels; ECG and EOG | MEG channels; auxiliary channels excluded |
| Prior information | Detected ECG and blink events; detected low-frequency intervals | Individual overlapping-spheres lead field (cortical surface) |
| Artifact model | Sequential PCA projectors: cardiac (13–40 Hz, ±0.04 s), blink (1.5–15 Hz, ±0.2 s), 1–7 Hz (detected intervals), 40–240 Hz (whole recording); 1 component each | Generalized eigendecomposition of epoch covariance against lead-field Gram matrix, per wavelet band |
| Threshold / selection | First component per category | Automatic SENSAI threshold; 12-cycle epochs |
| Rejection of data | None | None (ENOVA rejection disabled) |
| Manual steps | None | None |

PCA, principal component analysis; SENSAI, Signal and Noise Subspace Alignment Index; ENOVA, GEDAI’s optional epoch and channel rejection.

### 2.2 Preprocessing, head models and source reconstruction

All processing used Brainstorm (Tadel et al., 2011) in MATLAB, following good-practice recommendations (Gross et al., 2013). Recordings were imported from BIDS, and the CTF third-order gradient compensation was applied. Power-line noise was removed with notch filters at 60 Hz and its harmonics up to 540 Hz, a 0.3-Hz high-pass filter was applied, and the data were resampled from 2400 Hz to 512 Hz. Individual T1-weighted MRIs were segmented with CAT (Gaser et al., 2024) to obtain cortical surfaces with a nominal resolution of 15,000 vertices, and MEG sensors were coregistered to each MRI in Brainstorm based on digitalized head points (Tadel et al., 2011). Individual head models are standard in MEG source imaging (Hedrich et al., 2017; Pellegrino et al., 2016, 2020a); here the forward model was computed on each participant’s cortical surface with the overlapping-spheres method (Huang et al., 1999). This head model was used as the GEDAI reference (Section 2.4) and, for the fingerprinting analysis, for source reconstruction with constrained (fixed-orientation) dSPM (Dale et al., 2000), the inverse method used in a previous OMEGA fingerprinting study (da Silva Castanheira et al., 2024). Imaging kernels were computed separately for the uncleaned, SSP and GEDAI recordings. The noise covariance was computed from empty-room recordings. Default Brainstorm parameters were used for the inverse solution (depth weighting with exponent 0.5 and weight limit 10, noise covariance regularization 0.1, SNR 3). The resulting database was copied into two identical branches, one cleaned with SSP and one with GEDAI.

### 2.3 SSP

The SSP branch was designed as a multi-category benchmark modelled on the OMEGA fingerprinting pipeline (da Silva Castanheira et al., 2021). It differs from the published pipeline in the upper edge of the high-frequency projector (240 Hz; 400 Hz in the original), chosen to stay below the Nyquist frequency (256 Hz) after resampling to 512 Hz. Otherwise, it used the same four projector categories as the published pipeline, so that SSP was applied as aggressively as in published fingerprinting work (da Silva Castanheira et al., 2021).

#### Algorithm and parameters

Four projector categories were estimated sequentially in the order cardiac, blink, low frequency and high frequency, each using Brainstorm’s native SSP process with principal component analysis and the first component selected. Cardiac and blink events were detected with Brainstorm’s native detectors on the ECG and vertical EOG channels identified in the channel metadata. Events were eligible for projector estimation only if they avoided recording edges (padding 0.04 s for cardiac and 0.2 s for blink events). When both event types were eligible, cardiac events within 0.25 s of a blink were removed from the cardiac set and the cardiac count rechecked. A cardiac projector required at least 20 eligible events, at most 200 events per minute and a median inter-event interval of at least 0.30 s; it was estimated from −0.04 to +0.04 s around each event in the 13–40 Hz band. A blink projector required at least 5 eligible events and at most 100 per minute and was estimated from −0.2 to +0.2 s in the 1.5–15 Hz band. The low-frequency (1–7 Hz) projector was estimated from intervals flagged by Brainstorm’s artifact detector (sensitivity 3, recordings of at least 61 s) when they totalled at least 2 s. The high-frequency (40–240 Hz) projector was estimated over the entire recording. Each projector removed one spatial component, and most recordings had three or four projectors (Supplementary Section S1).

### 2.4 GEDAI

GEDAI was run with its Brainstorm implementation and default parameters (automatic SENSAI threshold, epochs of 12 cycles; Ros et al., 2025), epoch and channel rejection were disabled, and the individual head model was used as the reference. Briefly, GEDAI compares the covariance of the data with a reference covariance computed from the lead field and, within wavelet frequency bands, removes the components least compatible with brain sources, with the threshold in each band chosen automatically by maximizing the Signal and Noise Subspace Alignment Index (SENSAI). The branch ran without manual intervention. Cleaned and artifact outputs were registered for all 821 acquisitions.

### 2.5 Outcome measures

We assessed two categories of outcome measures: sensor-space measures of what each method removes, and source-space measures of how reproducible and distinctive each individual’s brain activity remains after cleaning (fingerprinting).

#### 2.5.1 Sensor space

Each cleaned recording was compared with its own uncleaned recording. We quantified spectral change, suppression of activity time-locked to cardiac and blink events, overall signal modification and posterior alpha power. Effective cleaning is expected to suppress event-locked activity and attenuate artifact-dominated frequencies, while leaving the rest of the signal and physiological rhythms such as posterior alpha largely unchanged.

##### Spectral change

Power spectral densities were computed for each sensor with Welch’s method (2-s Hamming windows, 50% overlap, 0.5-Hz resolution) and integrated over delta to gamma frequency bands, and over the broadband range [1, 240] Hz. The change in each band was the median across sensors of

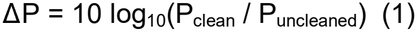

##### Event-locked suppression

Suppression was computed on the cardiac and blink events (Supplementary Section S2). Epochs (−0.2 to 0.4 s around cardiac events and −0.3 to 0.5 s around blinks) were averaged for each sensor and baseline-corrected, and the global field RMS across sensors, g(t), was computed. With M the mean of g(t)² over the epoch, suppression was

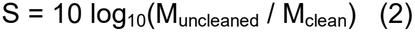

and the residual amplitude was √M, in fT. Because the evaluated events largely overlapped those used to estimate the SSP projectors, this measure may favour SSP.

##### Overall signal modification

For uncleaned data X and cleaned output Y (channels × samples), removed-signal energy was

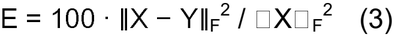

We also computed the mean across sensors of the correlation between uncleaned and cleaned time series. For GEDAI, we checked that the saved artifact A equalled the difference between uncleaned data B and cleaned output G, using the artifact identity error □(B − G) − A □/□ B – G □ (Frobenius norms).

Posterior alpha. From the same spectra, we computed alpha (8–13 Hz) power over occipital and parietal sensors (median 84 per recording) and report its change in dB, the change in relative alpha (alpha over 1–40 Hz power, in percentage points), and the correlation of the alpha topography across all sensors between uncleaned and cleaned data.

#### 2.5.2 Source space: fingerprinting

In source space, we asked whether cleaning changes how reproducible and distinctive each individual’s brain activity is, using MEG fingerprinting. We adapted the spectral and connectivity fingerprinting of da Silva Castanheira et al. (2021, 2024, 2025), which used and made available the SSP cleaning procedure, and followed methodological recommendations for MEG fingerprinting (Sareen et al., 2021; Colenbier et al., 2023). Because the aim was to compare cleaning procedures, we restricted the analysis to two complementary feature families that gave robust identification in the original work: regional power spectra and beta-band amplitude envelope connectivity (da Silva Castanheira et al., 2021).

From each recording we used two adjacent 120-s segments, A = [5, 125) s and B = [125, 245) s, so that the amount of data was identical across recordings; segments of this length yield stable regional spectra (Wiesman et al., 2022) and allow fingerprinting (da Silva Castanheira et al., 2021). The 44 recordings shorter than 245 s were excluded, leaving 777 recordings from 358 participants. Regional time series were extracted from the 68 parcels of the Desikan–Killiany atlas (Desikan et al., 2006) as the first principal component of each parcel within each segment (Tadel et al., 2011; Brkić et al., 2023).

We applied fingerprint analysis over the broadband power spectrum density (PSD, Welch method: 2sec window length 50% overlap) from 0 to 150 Hz across all parcels, as in the original work (da Silva Castanheira et al., 2021); band-limited spectral fingerprints (delta, theta, alpha, beta, gamma [30, 50) and high gamma [50, 150] Hz) were supplementary. We also applied fingerprint analysis on the functional connectivity (FC) matrix limited in the beta-band (13-30 Hz). As a connectivity metric we used amplitude envelope correlation (AEC). Specifically, fingerprint analysis was performed twice on FC using AEC and orthogonalized AEC. Recent findings on neural-fingerprints showed that individual identification accuracy, when classifying using FC, is strictly related to the usage of brain anatomy. For this reason we decided to use a methodology in which volume conduction is maximally reduced. In fact, orthogonalized AEC, reduces spurious zero-lag coupling due to source leakage (Hipp et al., 2012), at the cost of lower identification accuracy than uncorrected AEC (Sareen et al., 2021). We also report the mean and median AEC across edges as measures of overall connectivity strength.

For each feature family and condition, we computed the Pearson correlation between segment A of each recording and segment B of every recording, with all 777 recordings as candidates. Self-similarity was the correlation of a recording with itself, other-similarity its mean correlation with all other recordings, and differentiability (Dself) the difference between the two divided by the standard deviation of the correlations with other recordings, averaged over the two directions (da Silva Castanheira et al., 2021). Identification accuracy was the proportion of recordings whose self-similarity was the unique maximum, averaged over the A-to-B and B-to-A directions (chance level 0.13%). Because other recordings of the same participant were among the candidates, this measures the identifiability of a recording across its two segments, not of participants across sessions.

### 2.6 Statistical analysis

We compared the uncleaned data, SSP and GEDAI cleaned data. Because recordings are nested within participants, all inferences used participant means, computed separately for each condition. Sensor-space outcomes are expressed relative to the uncleaned data, so SSP and GEDAI were compared directly: for each outcome, the paired difference SSP − GEDAI was tested with two-sided Wilcoxon signed-rank tests, and we report its mean and median with 95% percentile bootstrap confidence intervals (10,000 participant resamples), Cohen’s dz and the proportion of participants with a positive difference. Holm correction was applied across the 13 main outcomes (Supplementary Table S1) and, separately, across the three posterior alpha outcomes.

For fingerprinting, Dself for broadband spectra and for beta AEC were the primary outcomes, the corresponding identification accuracies secondary, Dself in the six spectral bands supplementary, and mean and median AEC exploratory, with Holm correction within each family (2, 2, 6 and 2 tests). The remaining 22 outcomes were not tested. SSP and GEDAI were compared as for the sensor-space outcomes. All three conditions were then compared with Friedman tests (Holm correction across 12 tests; effect size Kendall’s W), followed by Wilcoxon signed-rank tests of SSP − uncleaned and GEDAI − uncleaned (Holm correction across 24 contrasts), with bootstrap confidence intervals and dz as above. For the cortical maps (post hoc), each parcel’s mean orthogonalized beta AEC with the other 67 parcels and its alpha power were compared between each method and the uncleaned data with paired t tests, Benjamini–Hochberg-corrected across the 68 parcels. In all figures, the uncleaned data are shown in grey, SSP in blue and GEDAI in vermilion. Outcomes with continuous participant values are shown as individual points with half-violin densities, medians and interquartile ranges. Identification accuracy takes only a few discrete values per participant, and its group value is by definition a mean; it is therefore shown as individual points with a bar for the mean and its 95% bootstrap confidence interval. Recording-level versions of Figures 1C, 2 and 4–6 are given in Supplementary Figures S1–S4. Unless stated otherwise, significance marks refer to two-sided paired Wilcoxon signed-rank tests on participant means, Holm-corrected across the 13 main outcomes (posterior alpha: across its three outcomes; fingerprinting: see above); ***, p < 0.001.

**Figure 1.**
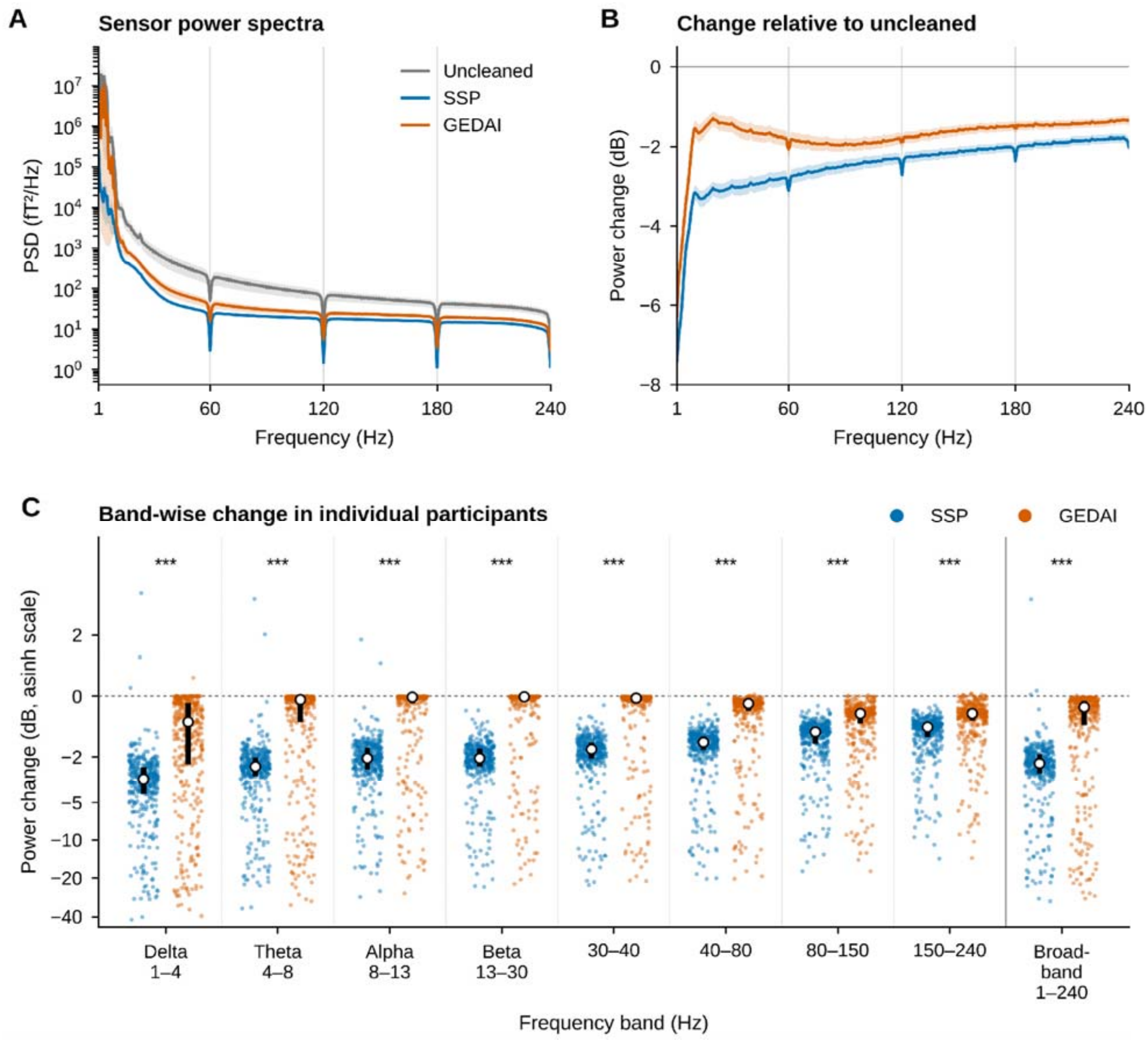
Spectral change. (A) Sensor-averaged power spectral density of the uncleaned, SSP and GEDAI outputs (participant means ± SE, n = 377 participants, 821 recordings). (B) Change in power, 10 log10 (clean/uncleaned; Eq. 1), by frequency. (C) Band-wise change in individual participants: each dot is a participant mean, open circles mark medians and bars the interquartile range; the vertical axis uses an inverse hyperbolic sine scale, approximately linear within ±1.5 dB and logarithmic beyond, so that values near zero and the strongly attenuated tail are visible together. ***, Holm-corrected p < 0.001 (SSP versus GEDAI). Negative values indicate attenuation. The frequency-resolved curves average linear PSDs across sensors before the dB ratio. Band values (Supplementary Table S1) are medians across sensors. The dips at 60, 120, 180 and 240 Hz coincide with the notch-filter frequencies.

### 2.7 Sensitivity and descriptive analyses

The following analyses were defined after inspection of the primary results and are post hoc. (i) **Baseline rest only**: the analysis was repeated on the 659 baseline-rest recordings (376 participants), excluding restaftertask and restaftersleep. (ii) **Artifact identity outliers**: the analysis was repeated after excluding recordings with GEDAI artifact identity error above 0.05, 0.1 and 0.5 (Supplementary Section S3); this is a sensitivity analysis, not a quality-control exclusion, and all recordings were kept in the primary analysis. (iii) **SSP projector acceptance**: event-locked suppression was summarized separately for recordings with and without an accepted cardiac or blink projector. (iv) **Weak and negative suppression**: we counted recordings and participant means with suppression below 0, 1 and 3 dB. (v) **Associations**: Spearman correlations, with 95% bootstrap confidence intervals, between SSP and GEDAI changes across participants in each band, and between SSP suppression and the detected-event rate or the uncleaned event-locked amplitude across recordings with an accepted projector. (vi) **Connectivity estimator**: We repeated beta-band fingerprinting after both SSP and GEDAI using the same parcel time series for the two Brainstorm Hilbert-envelope estimators. The orthogonalized estimator averages the absolute correlations obtained in the two directions of pairwise orthogonalization. The non-orthogonalized estimator correlates the two amplitude envelopes directly, retaining the sign. (vii) Independent cohort: we repeated both cleaning branches and the fingerprinting analysis in 164 participants of WAND (McNabb et al., 2025), recorded on a 275-channel CTF system at another site, with the same segment lengths, parcellation, features and identification metrics. SSP and GEDAI were applied to the same recordings, so the comparison between methods is paired, as in OMEGA (Supplementary Section S4).

### 2.8 Software

Analyses were run in MATLAB R2024b (Update 5) on Ubuntu 24.04.5 LTS, using Brainstorm 3.261030 (30 October 2026; commit 9058496), the GEDAI Brainstorm plugin (GEDAI-master snapshot ebe71d6) and CAT26.0.3 (revision 3516) with the Brainstorm SPM12 plugin (revision 7771). Statistical tests used the MATLAB Statistics and Machine Learning Toolbox. Figures were drawn in Python 3.13 with Matplotlib 3.11.

## 3 Results

### 3.1 SSP projector coverage

SSP accepted a high-frequency projector in every recording, a cardiac projector in 790 (96.2%), a blink projector in 695 (84.7%) and a low-frequency projector in 675 (82.2%; Supplementary Section S1). Event-locked suppression could be evaluated in 816 recordings (375 participants) for cardiac events and in 815 (376 participants) for blinks (Supplementary Section S1).

### 3.2 Spectral change

SSP reduced power more than GEDAI in every frequency band (Figs. 1 and 2; Supplementary Table S1). Across participants, the median broadband change was −2.30 dB with SSP and −0.29 dB with GEDAI (mean paired difference −1.47 dB, 95% CI [−1.66, −1.24]; dz = −0.70). The difference was largest at low frequencies, with a median paired difference of −2.25 dB [−2.33, −2.14] in the delta band and −2.14 dB [−2.22, −2.02] in the theta band, and it decreased with frequency, to −0.51 dB [−0.56, −0.47] at 80–150 Hz and −0.38 dB [−0.43, −0.33] at 150– 240 Hz. Below 80 Hz, median GEDAI changes were within −0.2 dB of zero in every band except delta (−0.72 dB). Median SSP changes ranged from −3.19 to −0.87 dB. GEDAI also attenuated the two highest bands (median −0.47 dB in each). The proportion of participants in whom GEDAI attenuated power more than SSP ranged from 0.8% (30–40 Hz) to 14.1% (150–240 Hz).

**Figure 2.**
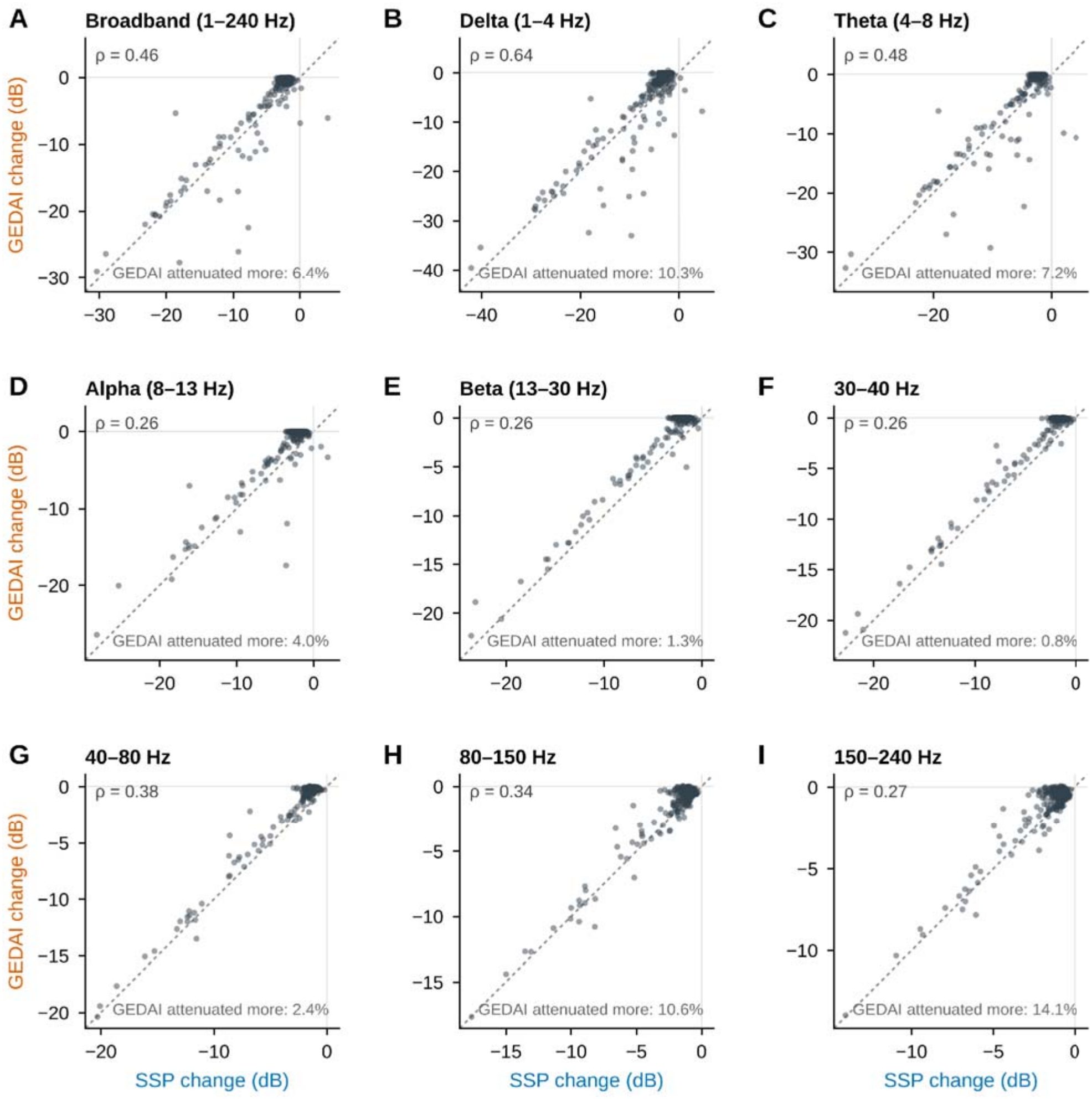
Spectral change in individual participants. (A–I) Paired power changes for broadband and the eight frequency bands. Each point is a participant mean (dB), with SSP on the horizontal axis and GEDAI on the vertical axis. Each panel gives the Spearman correlation (ρ) and the percentage of participants below the line, in whom GEDAI attenuated more than SSP. N = 377 participants, 821 recordings. Distributions and paired comparisons are reported in Figure 1 and Supplementary Table S1.

Participant-level displays (Fig. 2) showed that these group differences reflected a consistent shift across most participants: in every band most paired differences lay below zero, and the shift was tightest in the beta and 30–40 Hz bands (dz = −2.85 and −2.84). The distributions of change were nonetheless strongly skewed for both methods. Most participants clustered within a few decibels of zero, and a minority showed attenuation of 10 dB or more; in these participants both methods attenuated strongly, and the paired values mostly lay close to the identity line, with some participants in whom GEDAI attenuated more than SSP. Changes under the two methods were positively correlated across participants (Spearman ρ = 0.46, 95% CI [0.36, 0.56] for broadband power), most strongly in the delta band (0.64) and least in the alpha, beta and 30–40 Hz bands (0.26). The frequency-resolved mean change for GEDAI (Fig. 1B) was about −1.3 to −2 dB above 10 Hz, larger in magnitude than the band medians. The two summaries differ in their aggregation across sensors and participants and should be read together with the participant distributions. The ratio curves showed narrow dips at 60, 120 and 180 Hz, the notch-filter frequencies, and the spectra showed no residual line-noise peaks (Fig. 1A).

### 3.3 Event-locked artifact suppression

SSP suppressed cardiac and blink activity more than GEDAI (Figs. 3 and 4; Supplementary Table S1). For cardiac events, median suppression across participants was 7.44 dB with SSP and 0.98 dB with GEDAI (mean paired difference 3.77 dB [3.09, 4.41]; median 5.09 dB [4.77, 5.43]; dz = 0.58), and SSP suppressed more in 87.2% of participants. For blinks, median suppression was 10.18 dB with SSP and 5.86 dB with GEDAI (mean difference 3.11 dB [2.48, 3.73]; median 2.71 dB [2.23, 3.08]; dz = 0.51; 83.5% of participants).

**Figure 3.**
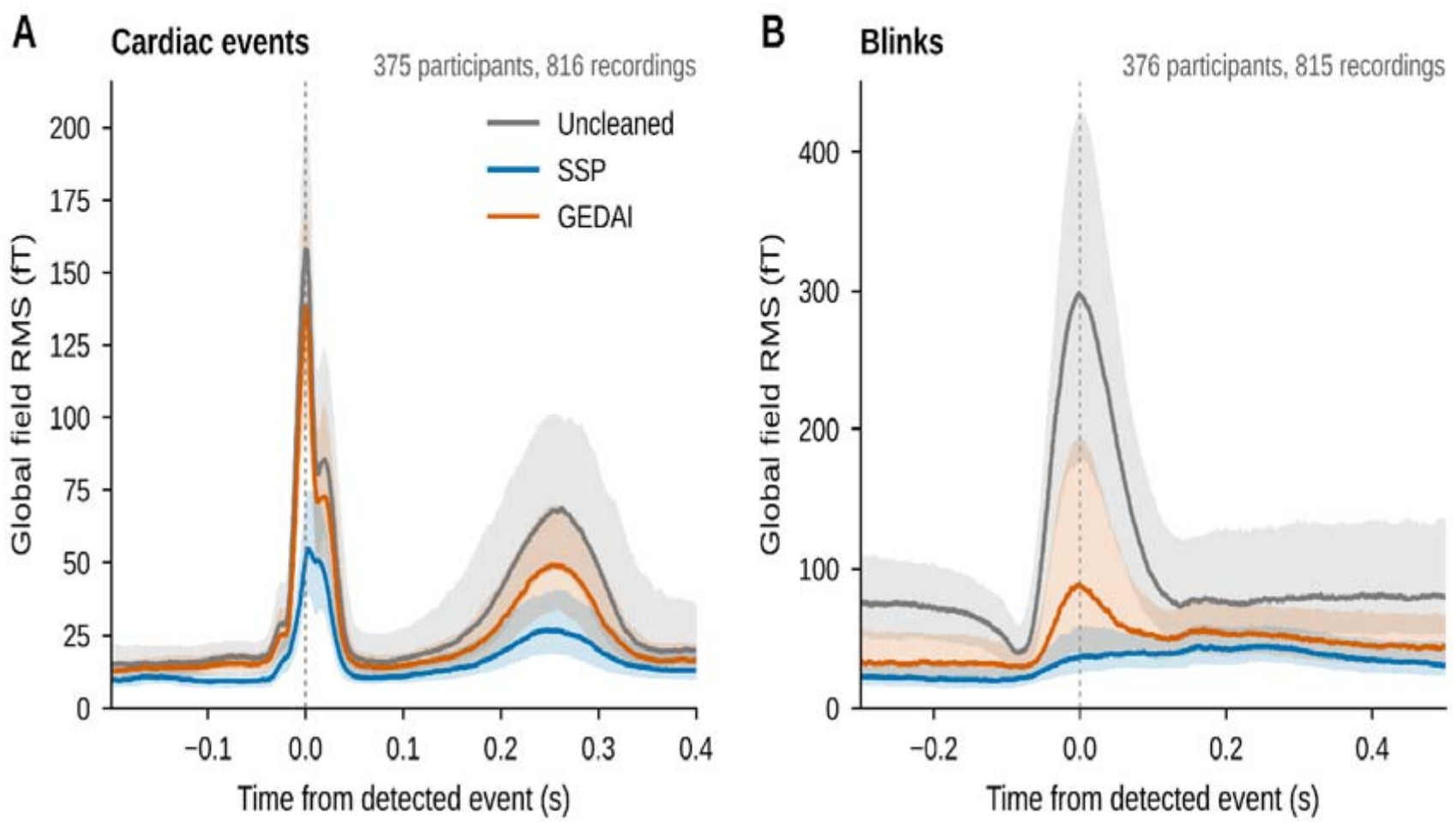
Event-locked activity, group time courses. Global field RMS around (A) cardiac events (375 participants, 816 recordings) and (B) blinks (376 participants, 815 recordings) for the uncleaned data, SSP and GEDAI; curves show the median across recordings and shaded areas the interquartile range; the dotted vertical line marks the detected event. Suppression in individual participants is shown in Figure 4, and participant-weighted mean time courses (± SE) in Supplementary Fig. S5.

**Figure 4.**
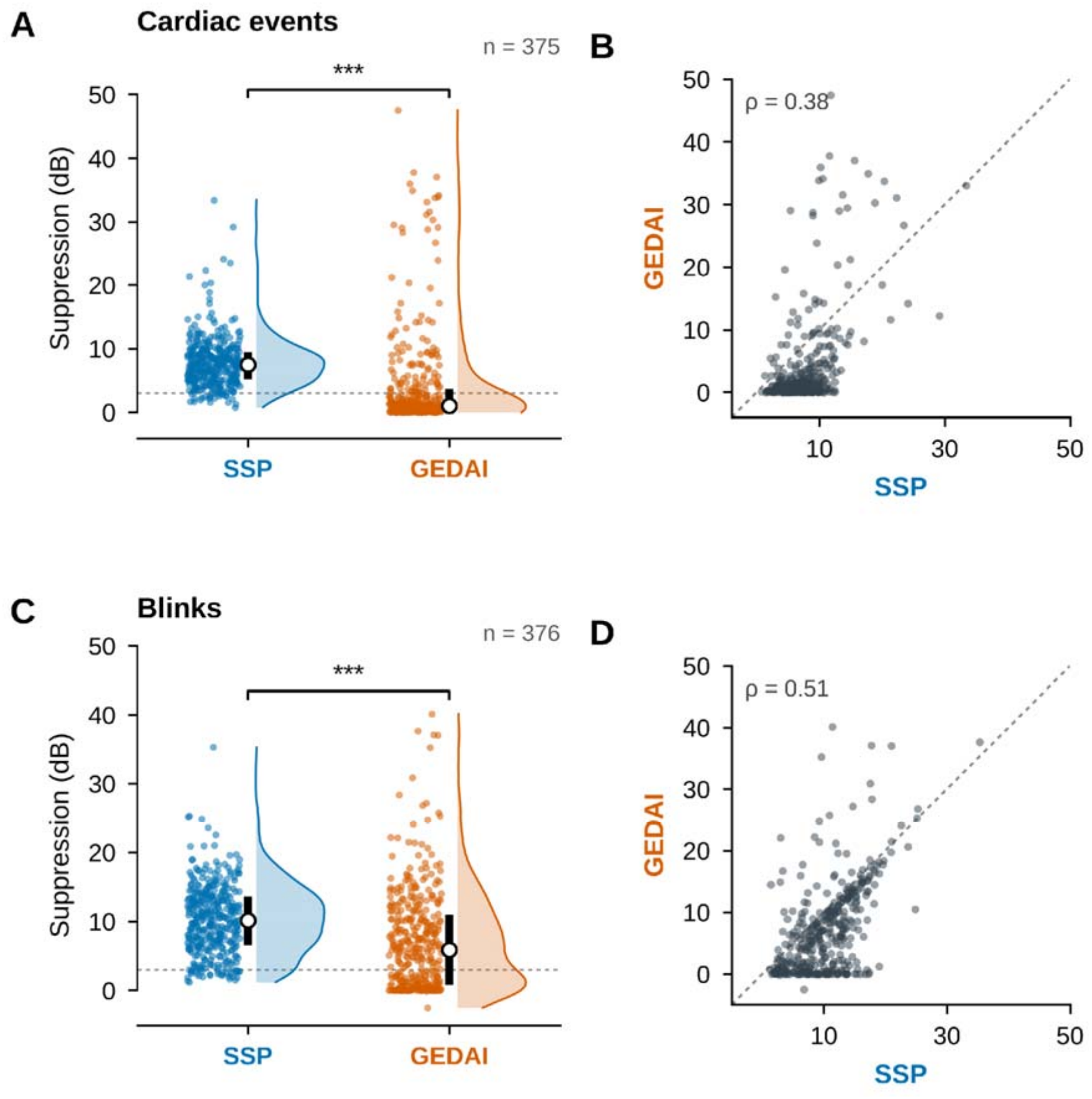
Event-locked artifact suppression in individual participants: cardiac (A, B; 375 participants, 816 recordings) and blink (C, D; 376 participants, 815 recordings). (A, C) Participant means (dots) and their distributions (half-violins) for SSP and GEDAI; open circles mark medians and bars the interquartile range; the dotted line marks 3 dB. (B, D) Paired participant means, with the dotted identity line and the Spearman correlation (ρ); points below the line indicate greater suppression by SSP. Positive values indicate reduction; significance brackets show the Holm-corrected SSP–GEDAI comparisons (Supplementary Table S1).

GEDAI suppression was weak in many recordings, especially for cardiac events. Cardiac suppression was below 3 dB in 73.8% of recordings and in 72.5% of participant means, and below 1 dB in 54.7% of recordings. For blinks, 41.7% of recordings and 38.8% of participant means were below 3 dB. GEDAI increased event-locked power (suppression below 0 dB) in 24 of 816 cardiac (2.9%) and 20 of 815 blink (2.5%) recordings, corresponding to 6 and 5 participant means. SSP had no recording with negative suppression and fewer than 9% of recordings below 3 dB for either event type. We did not investigate the correlates of negative GEDAI suppression.

In absolute terms, the median participant-level event-locked RMS for cardiac epochs was 48.3 fT (IQR 37.7–66.4) in the uncleaned data, 20.7 fT (16.5–28.9) after SSP and 38.7 fT (31.8–47.8) after GEDAI. For blink epochs it was 128.0 fT (88.8–175.8), 35.9 fT (28.7–49.4) and 60.1 fT (39.5–87.6), respectively.

In the median time courses (Fig. 3), the uncleaned data showed a sharp cardiac-locked peak at the detected R wave (global field RMS 158 fT), a second, broader peak around 0.26 s (69 fT) and a blink-locked peak around time zero (298 fT). SSP reduced the cardiac peak to 54 fT, the late cardiac peak to 27 fT and the blink peak to 39 fT. GEDAI preserved the shape of all three peaks and reduced them less, to 139, 49 and 88 fT, respectively. The participant-weighted mean time courses (Supplementary Fig. S5) showed the same ordering of the three conditions but were dominated by a minority of recordings with very large amplitudes: the uncleaned mean curves rose towards the end of both epochs, had wide standard-error bands and showed abrupt steps, which may reflect imperfect event detection.

At the participant level (Fig. 4), SSP cardiac suppression formed a compact distribution around its median. GEDAI cardiac suppression was concentrated near 0 dB with a long tail towards high values. In the 12.8% of participants in whom GEDAI suppressed cardiac activity more than SSP, the advantage was often large, so the two methods did not simply differ by a constant offset. Blink suppression was more broadly distributed for both methods, and paired values fell on both sides of the identity line.

The SSP advantage was concentrated in recordings with an accepted projector of the corresponding category. Where a cardiac projector was accepted (790 recordings, 364 participants), the mean paired difference in cardiac suppression was 3.97 dB (median 5.23 dB). In the 26 evaluated recordings (17 participants) without a cardiac projector, it was −1.24 dB (median 0.73 dB). For blinks, the corresponding values were 3.53 dB (median 2.94 dB; 695 recordings, 341 participants) with an accepted projector and −0.13 dB (median 1.48 dB; 120 recordings, 86 participants) without. In recordings with an accepted projector, SSP suppression correlated with the detected blink rate (Spearman ρ = 0.26 [0.16, 0.36]) but not with the cardiac rate (ρ = −0.06 [−0.16, 0.04]), and more strongly with the uncleaned event-locked amplitude (ρ = 0.54 [0.46, 0.62] for cardiac and 0.72 [0.64, 0.78] for blink events). The accuracy of event detection itself could not be assessed, because no independently annotated events were available.

### 3.4 Overall signal modification

SSP modified the input more than GEDAI (Fig. 5; Supplementary Table S1). Median removed-signal energy across participants was 52.8% with SSP and 23.5% with GEDAI (mean paired difference 22.6 percentage points [20.5, 24.8]; dz = 1.07), and median sensor correlation with the input was 0.721 and 0.909 (mean difference −0.150 [−0.161, −0.139]; dz = −1.37). SSP had the lower correlation in 91.5% of participants. No SSP recording had removed-signal energy above 100%, as expected for a projection. GEDAI exceeded 100% in 35 recordings (24 participants), by at most 0.62 percentage points, which is possible for a non-orthogonal transformation; these values were not clipped.

**Figure 5.**
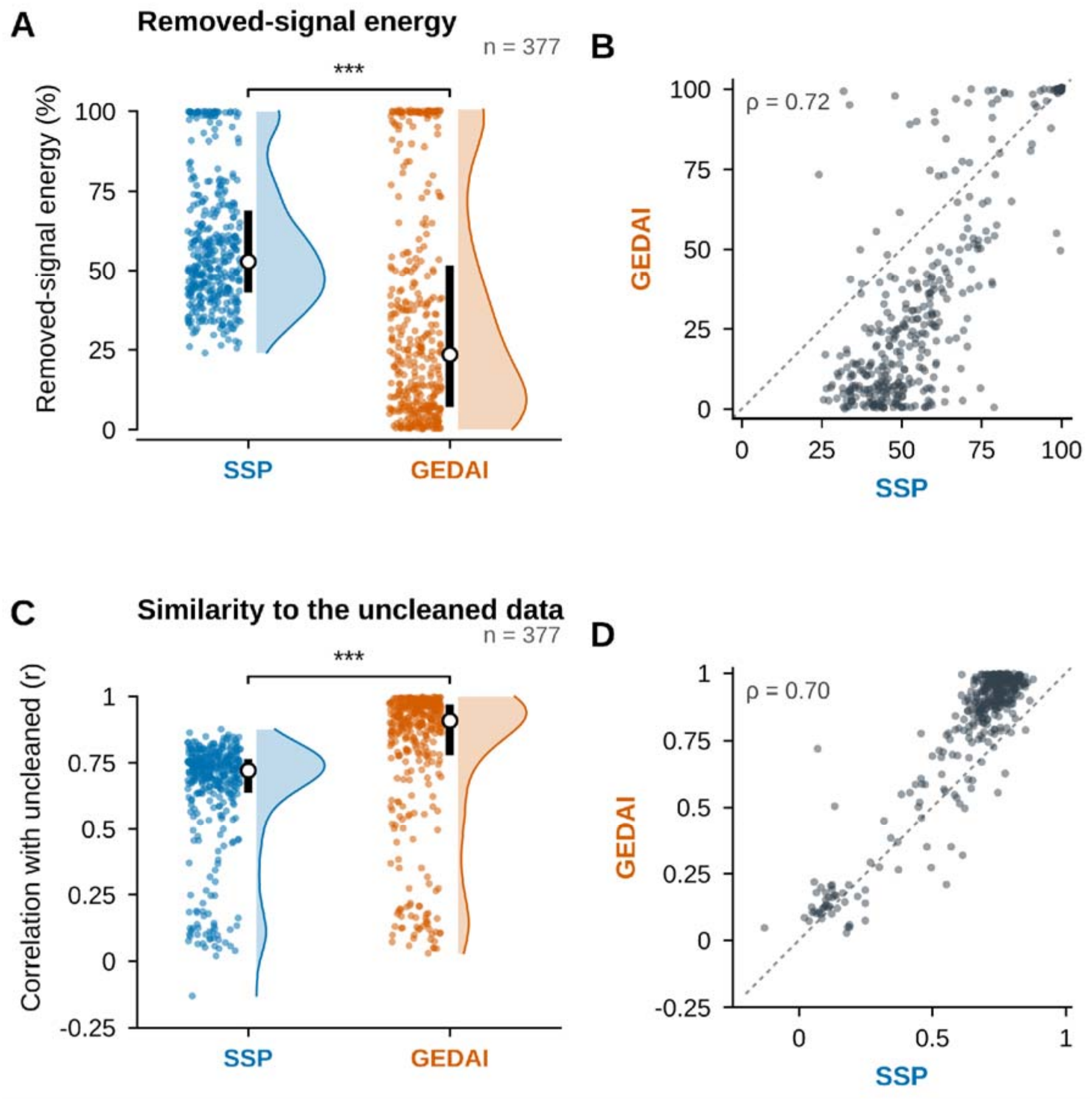
Overall signal modification in individual participants: removed-signal energy (%, A, B) and mean sensor correlation with the uncleaned data (r, C, D); 377 participants, 821 recordings. Panel layout as in Figure 4; differences in removed energy are in percentage points (Supplementary Table S1).

The participant-level values (Fig. 5) showed different distributions for the two methods. SSP removed a substantial fraction of the signal energy in almost every participant (5th percentile of participant means, 32.7%). GEDAI removed very little in many participants (5th percentile, 0.8%) and a large fraction in a minority. A group of participants had very high removed energy and low correlation with the uncleaned data under both methods (5th percentile of correlation, 0.10 for SSP and 0.12 for GEDAI), and their paired values lay near the identity line, suggesting recordings in which both methods treated much of the signal as artifact.

### 3.5 Posterior alpha

SSP reduced posterior alpha power more than GEDAI (Supplementary Table S2; median change −1.83 dB versus −0.01 dB; mean paired difference −1.63 dB [−1.76, −1.49]; dz = −1.21; Holm-corrected p < 0.001), and GEDAI left alpha topography closer to the uncleaned data (median correlation 0.851 versus 0.9995; mean difference −0.083 [−0.101, −0.064]). Relative alpha changed little at the median with either method (median change 0.74 and 0.64 percentage points). The median paired difference was −0.30 percentage points [−0.58, −0.18], and the mean paired difference was −1.72 percentage points [−2.26, −1.24]. The median of the paired differences need not equal the difference between the two marginal medians. Relative alpha also depends on attenuation of the 1–40 Hz denominator and is therefore less straightforward to interpret than absolute alpha power.

At the participant level (Fig. 6), posterior alpha power followed the pattern of the broadband spectrum: a compact SSP distribution about 2 dB below zero and a GEDAI distribution concentrated at 0 dB with a long negative tail. SSP lowered topographic similarity moderately in most participants. GEDAI left alpha topography almost unchanged in most participants and lowered it markedly in a minority, in some below the value obtained with SSP.

**Figure 6.**
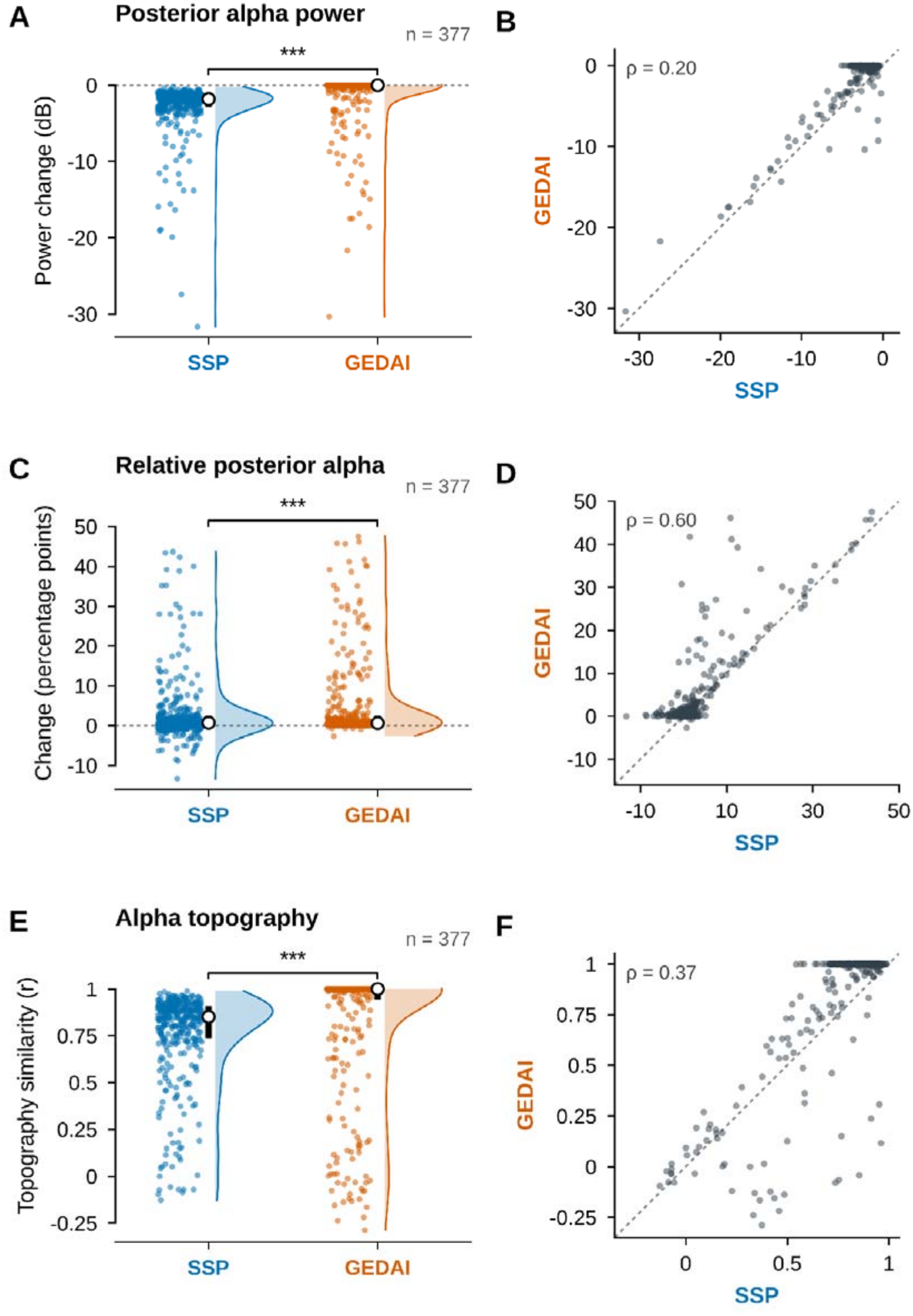
Posterior alpha in individual participants: change in posterior alpha power (dB; A, B), change in relative posterior alpha (percentage points; C, D) and alpha topography similarity with the uncleaned data (r; E, F); 377 participants, 821 recordings. Panel layout as in Figure 4; Holm correction across these three outcomes. Relative alpha depends on attenuation of the 1–40 Hz denominator and is not interpreted as a main outcome.

### 3.6 Source-level fingerprinting

Of the 821 acquisitions, 777 (358 participants) were long enough for the two 120-s segments. As specified in Section 2.6, broadband PSD and beta-AEC Dself were the primary fingerprinting outcomes, identification accuracy was secondary, band-wise Dself was supplementary, and AEC strength was exploratory.

Regional spectra identified most recordings after both cleaning methods. Broadband differentiability was modestly higher after SSP than after GEDAI (Dself 2.96 versus 2.70; mean paired difference 0.25, 95% CI [0.14, 0.37]; dz = 0.22; Holm-adjusted p < 0.001) (Fig. 7A). Identification accuracy did not differ significantly (77.4% versus 78.6%; difference −1.2 percentage points [−5.1, 2.7]; dz = −0.03; adjusted p = 0.88). At the recording level, broadband accuracy was 76.7% after SSP and 74.8% after GEDAI, so the small difference in accuracy changed sign with the level of aggregation (Fig. 7C). The higher differentiability after SSP was accompanied by lower similarity between different recordings. Other-similarity was 0.50 after SSP and 0.64 after GEDAI, and self-similarity was 0.92 and 0.95 (descriptive). Among the supplementary bands, SSP gave slightly higher Dself than GEDAI in the theta (difference 0.13 [0.04, 0.22]; dz = 0.15; adjusted p = 0.033) and beta bands (0.14 [0.06, 0.23]; dz = 0.17; adjusted p = 0.042); the delta, alpha, gamma and high-gamma differences were not significant (adjusted p ≥ 0.09; Supplementary Fig. S6).

**Figure 7.**
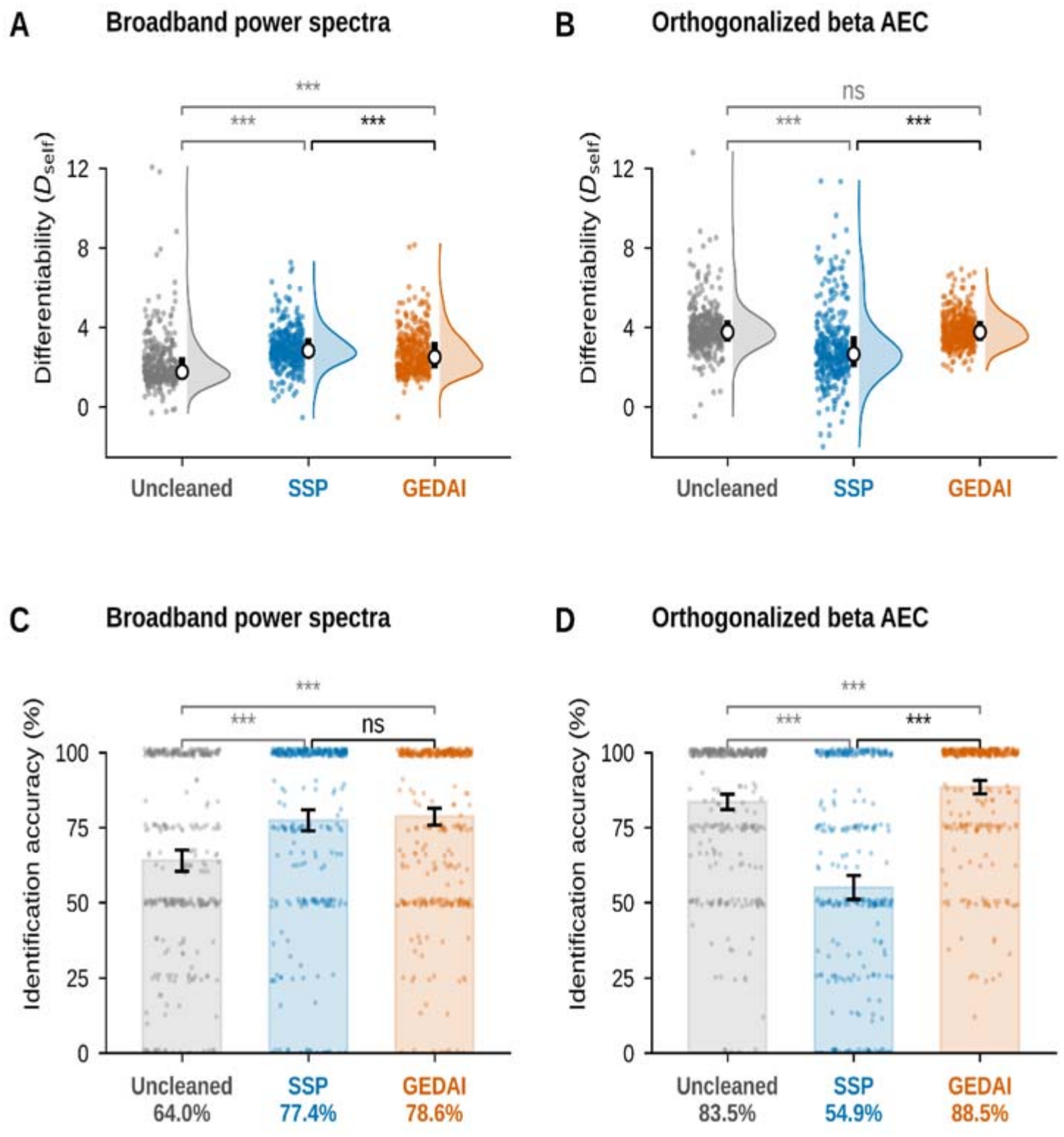
Source-level fingerprinting (777 recordings, 358 participants). (A, B) Differentiability (Dself) of broadband (0–150 Hz) regional power spectra and of beta-band (13–30 Hz) orthogonalized amplitude envelope connectivity. (C, D) Bidirectional exact-recording identification accuracy (chance level 0.13%). In A and B, dots are participant averages (358 participants), half-violins show their distribution, and open circles and bars mark medians and interquartile ranges. In C and D, dots are participant-level identification accuracies (jittered, as they take discrete values), bars show their mean with 95% bootstrap confidence intervals, and means are listed below each condition; paired-difference confidence intervals are reported in Supplementary Table S3. Black brackets: SSP − GEDAI comparisons (two-sided Wilcoxon signed-rank tests, Holm-corrected within the primary and secondary families). Grey brackets: post hoc contrasts with the uncleaned data (Holm-corrected across 24 tests). ns, p ≥ 0.05; *, p < 0.05; **, p < 0.01; ***, p < 0.001. Self- and other-similarity, AEC strength and band-wise results are shown in Supplementary Figures S6 and S7.

Orthogonalized beta-band connectivity separated the methods more clearly. Differentiability was higher after GEDAI than after SSP (Dself 3.87 versus 2.99; mean paired difference −0.88 [−1.07, −0.68]; dz = −0.47; adjusted p < 0.001) (Fig. 7B), and so was identification accuracy (88.5% versus 54.9%; difference −33.6 percentage points [−37.9, −29.1]; dz = −0.80; adjusted p < 0.001) (Fig. 7D). After SSP, the connectivity pattern was less similar both to itself in the other segment (self-similarity 0.50 versus 0.78 after GEDAI) and to other recordings (other-similarity 0.16 versus 0.29; descriptive; Supplementary Fig. S7). Overall connectivity strength was also lower after SSP (exploratory; Fig. 8): mean edge AEC was 0.041 after SSP and 0.073 after GEDAI (difference −0.033 [−0.037, −0.028]; dz = −0.76; adjusted p < 0.001), and median edge AEC was 0.035 and 0.052 (difference −0.018 [−0.020, −0.015]; dz = −0.62; adjusted p < 0.001).

**Figure 8.**
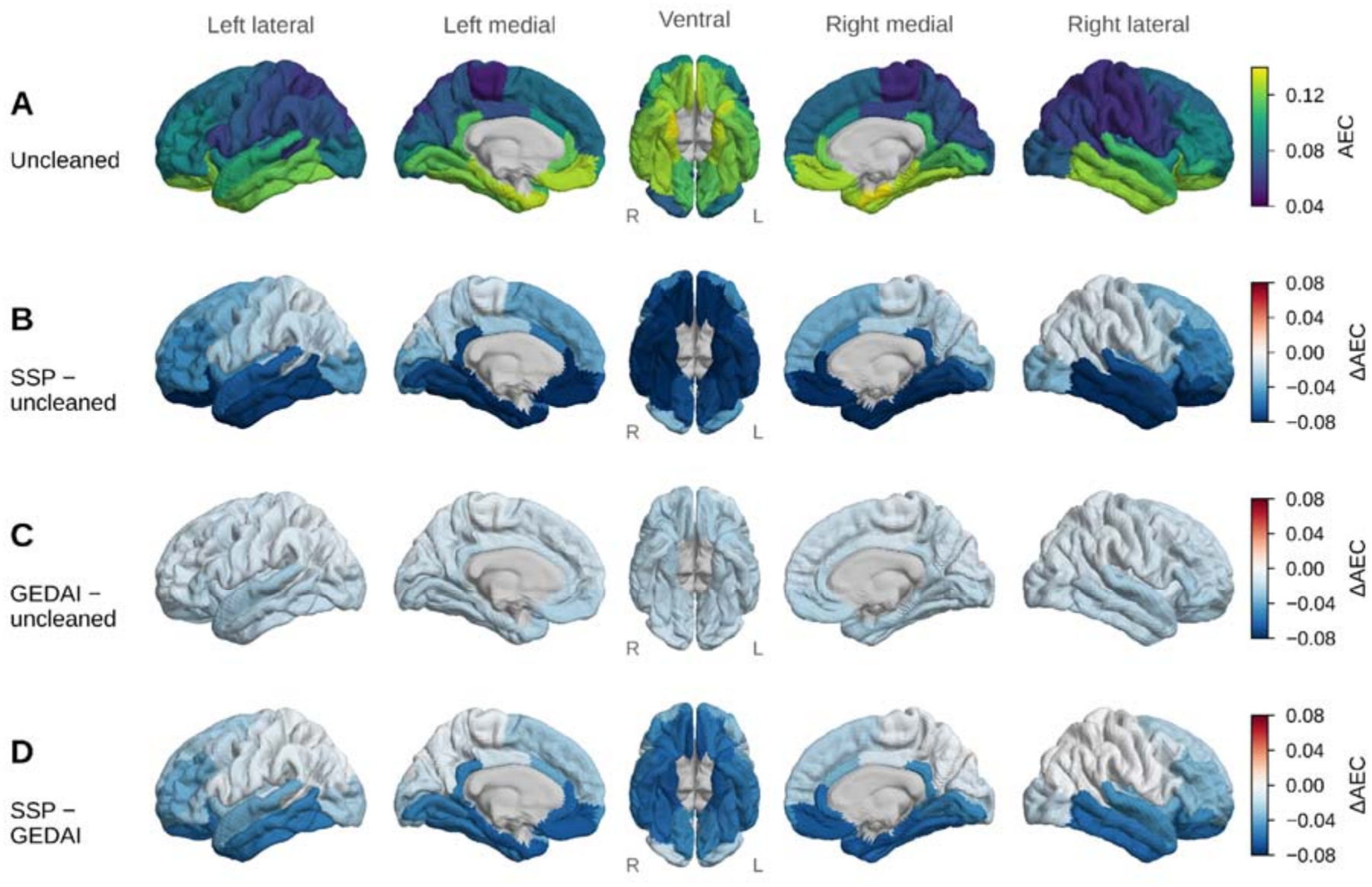
Cortical distribution of orthogonalized beta-band connectivity (777 recordings, 358 participants). (A) Mean orthogonalized 13–30 Hz amplitude envelope correlation (AEC) of each Desikan–Killiany parcel with the other 67 parcels in the uncleaned data. (B) SSP − uncleaned and (C) GEDAI − uncleaned paired differences in parcel AEC (participant means). (D) SSP − GEDAI difference (descriptive). Negative values indicate lower connectivity after cleaning. All 68 parcels in B and C differed from the uncleaned data (paired t tests, Benjamini–Hochberg q < 0.05 across the 68 parcels; post hoc). Lateral, medial and ventral views of the fsaverage5 pial surface; the ventral view is seen from below, with the right hemisphere on the left. Values are parcel-wise; no spatial smoothing was applied.

These differences in normalized AEC cannot be explained by uniform attenuation of beta-band power alone. In the post hoc estimator comparison (Fig. 9), identification accuracy increased from 54.93% to 94.48% after SSP and from 88.50% to 93.13% after GEDAI when orthogonalization was omitted. Without orthogonalization, the GEDAI minus SSP difference was −1.34 percentage points (95% CI −3.33 to 0.66, dz = −0.07, adjusted p = 0.263). Mean Dself was higher after SSP (4.39) than after GEDAI (3.87), reversing the ordering observed with orthogonalized AEC (GEDAI minus SSP without orthogonalization, −0.52, 95% CI −0.68 to −0.36, dz = −0.34, adjusted p < 0.001). The change in the GEDAI minus SSP contrast was −34.91 percentage points for accuracy (95% CI −39.22 to −30.56, dz = −0.84) and −1.40 for Dself (95% CI −1.56 to −1.24, dz = −0.90), both adjusted p < 0.001. In the independent WAND cohort (164 participants; Supplementary Section S4, Table S4 and Fig. S8), broadband spectra identified 89.9% of recordings after SSP and 93.0% after GEDAI (chance 0.61%; Holm-adjusted p = 0.79; Dself 2.66 versus 2.60, adjusted p = 0.065), whereas SSP yielded higher Dself for the band-limited spectra from delta to gamma (adjusted p < 0.001). With orthogonalized beta AEC, accuracy was 59.1% after SSP and 96.3% after GEDAI (GEDAI minus SSP 37.2 percentage points [30.2, 44.2]) and mean Dself was 2.67 and 4.14 (difference 1.48 [1.15, 1.80]), both adjusted p < 0.001. Without orthogonalization, accuracy was 97.0% and 99.1% (adjusted p = 0.63), and mean Dself was 4.53 and 4.27 (adjusted p = 1.00).

**Figure 9.**
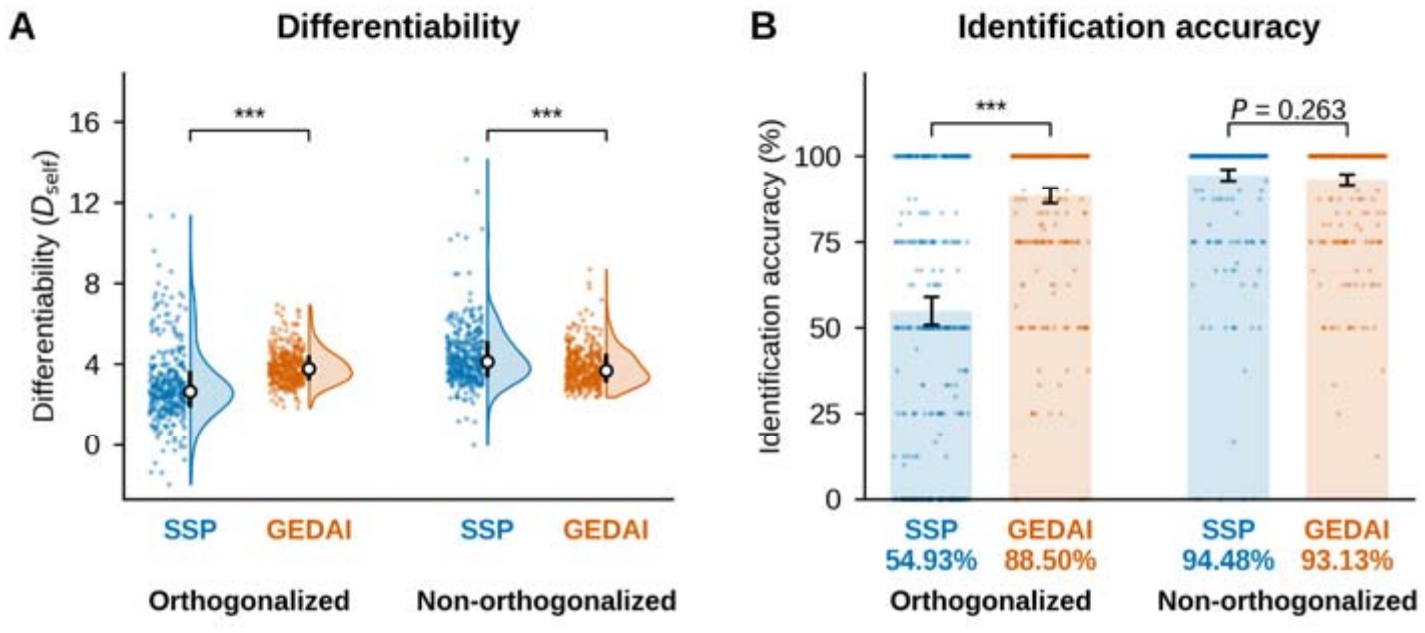
Identifiability differences between AEC and orthogonalized AEC. Differentiability (Dself) of beta-band (13–30 Hz) in orthogonalized amplitude envelope (AEC) connectivity vs non-orthogonalized (AEC) (Panel A). Differences in identification accuracy of beta-band (13–30 Hz) in orthogonalized amplitude envelope (AEC) connectivity vs non-orthogonalized (AEC) (Panel B). In A, dots are participant averages (358 participants), half-violins show their distribution, and open circles and bars mark medians and interquartile ranges. In B, dots are participant-level identification accuracies (jittered, as they take discrete values), bars show their mean with 95% bootstrap confidence intervals, and means are listed below each condition; Black brackets: SSP − GEDAI comparisons (two-sided Wilcoxon signed-rank tests, Holm-corrected within the primary and secondary families). ns, p ≥ 0.05; *, p < 0.05; **, p < 0.01; ***, p < 0.001.

Compared with the uncleaned data (post hoc; Supplementary Table S3), the Friedman test indicated differences among the three conditions for all 12 tested outcomes (Holm-adjusted p < 0.01). Both cleaning methods increased broadband spectral differentiability (SSP – uncleaned 0.79 [0.64, 0.93], dz = 0.56; GEDAI − uncleaned 0.53 [0.39, 0.67], dz = 0.39) and accuracy (uncleaned 64.0%; +13.4 and +14.6 percentage points), all with adjusted p < 0.001; the same held for delta and theta differentiability. For beta connectivity, the two methods departed from the uncleaned data differently. SSP lowered differentiability (−0.93 [−1.12, −0.75], dz = −0.52) and accuracy (−28.6 percentage points from 83.5% in the uncleaned data), both with adjusted p < 0.001. GEDAI did not change differentiability detectably (−0.05 [−0.17, 0.06]; adjusted p = 0.96) and increased accuracy slightly (+5.0 percentage points [2.7, 7.3]; dz = 0.23; adjusted p < 0.001). Both methods reduced mean and median AEC strength relative to the uncleaned data, SSP about three times as much as GEDAI (mean AEC −0.049 and −0.017; adjusted p < 0.001), in all 68 cortical parcels (Fig. 8B, C). Dself in the uncleaned data was descriptively higher than after either method in the gamma and high-gamma bands. None of these contrasts survived correction (adjusted p ≥ 0.07). In the alpha band, the Wilcoxon test indicated lower Dself after GEDAI than in the uncleaned data (adjusted p = 0.003), but the bootstrap interval for the mean difference included zero (−0.04 [−0.09, 0.02]). The mean difference was small; the signed-rank test and the bootstrap interval for the mean provide different summaries of the paired distribution.

In the post hoc sensitivity analyses (Section 2.7), all 13 main sensor-space effects kept their direction and their confidence intervals continued to exclude zero (Supplementary Table S5).

## 4 Discussion

### 4.1 Main findings

Artifact removal is an essential but potentially consequential step in MEG preprocessing. While the suppression of non-neural signals is necessary to improve data quality, cleaning methods inevitably modify the recorded signals, raising the question of how much neural information is retained and whether these modifications affect subsequent analyses. This trade-off is particularly relevant when comparing methods based on different assumptions about the nature and structure of artifacts.

In this context, we compared two automated approaches based on fundamentally different principles across 821 resting-state recordings from 377 participants: GEDAI, which uses a forward-model reference to identify activity compatible with cortical sources, and SSP, which identifies spatial patterns associated with specific events and frequency bands. Their effects were consistently different across several complementary measures. SSP provided stronger suppression of cardiac and blink activity, but also modified the recordings more extensively, attenuating broadband power and posterior alpha activity. GEDAI generally preserved the original recordings more closely, including their posterior alpha power and topography, but was less effective at suppressing physiological artifacts, particularly cardiac activity. These differences indicate that the performance of an artifact-removal method cannot be characterized by a single measure of signal reduction. Rather, the extent of artifact suppression needs to be considered alongside the physiological information that may be lost during cleaning.

This distinction is particularly important for SSP. By construction, SSP removes the spatial components associated with the estimated artifact patterns, irrespective of whether these components originate exclusively from non-neural sources. When an artifact and neural activity share similar field distributions, both can be attenuated by the same projector. In our data, SSP reduced signal energy by a median of 52.8%, compared with 23.5% for GEDAI, and produced substantially lower correlations with the original recordings. Importantly, the SSP effect was relatively consistent across participants, whereas GEDAI produced little modification in many recordings and much larger changes in a minority. This distribution suggests that GEDAI is more selective in the extent to which it modifies individual recordings, although it also indicates that its effects can vary considerably depending on the characteristics of the data.

Cleaning methods for MEG have mostly been compared on evoked responses, source localization or specific artifacts in small samples (Gonzalez-Moreno et al., 2014; Breuer et al., 2014; Haumann et al., 2016; Pellegrino et al., 2020b; Tuomaala et al., 2025), and more systematically in EEG (Delorme, 2023; Bailey et al., 2023; Miljevic et al., 2025). We combined artifact-suppression and signal-preservation measures from this literature, including posterior alpha as a physiological reference (Bailey et al., 2023; Hill et al., 2024), with a downstream benchmark that needs no ground truth, MEG fingerprinting (da Silva Castanheira et al., 2021; Sareen et al., 2021). To our knowledge, this is the first paired comparison of a forward-model-based, operator-independent method with event- and band-based SSP at the scale of hundreds of participants, and the first in which the fingerprinting comparison was repeated in an independent cohort: in the Welsh Advanced Neuroimaging Database (WAND; McNabb et al., 2025; 164 participants; Supplementary Section S4), spectral identification was again similar after both methods, and identification from orthogonalized beta-band connectivity was again markedly higher after GEDAI.

### 4.2 Spectral change and signal modification

SSP reduced power in every band, most at low frequencies, and removed a median of 52.8% of the signal energy, against 23.5% with GEDAI. This follows from the design of the benchmark: its 1–7 Hz and 40–240 Hz projectors, accepted in 82% and 100% of recordings, remove every source with a similar field pattern, brain activity included (von Ellenrieder et al., 2016), while these bands also carry ocular and muscle contamination (Uusitalo & Ilmoniemi, 1997; Haumann et al., 2016; Muthukumaraswamy, 2013). Changes of 1–3 dB are comparable to, or larger than, the effects that spectral markers are expected to capture, such as cortical gamma synchrony in stroke and in healthy participants (Pellegrino et al., 2019a, 2019b, 2024a, 2024b; Schuler et al., 2022) or the aperiodic exponent as a marker of excitation–inhibition balance (Donoghue et al., 2020; Duma et al., 2024b, 2025).

Concerning participant-level results, SSP shifted almost every participant by a similar amount, whereas GEDAI changed most recordings very little and a minority substantially, as expected from a data-driven threshold. In the most contaminated recordings, however, the paired values lay close to the identity line: despite their different principles, the two methods agreed on which recordings were heavily contaminated. This matters because artifact load is an individual property that can covary with age, clinical status or compliance; when cleaning removes different amounts of signal in different individuals, differences in artifact load can appear as differences in brain activity, as head motion does in fMRI connectivity (Power et al., 2012).

### 4.3 Event-locked artifact suppression

The comparison of event-locked activity revealed a clear advantage of SSP in suppressing both cardiac and blink-related signals. Median cardiac suppression was 7.44 dB with SSP and 0.98 dB with GEDAI, while median blink suppression was 10.18 dB and 5.86 dB, respectively. These differences are consistent with the design of SSP, which explicitly estimates spatial projectors from event-related activity, and were partly expected, because the events used to evaluate suppression largely overlapped those used to estimate the projectors. When a projector corresponding to the relevant artifact was accepted, SSP generally achieved substantially greater suppression than GEDAI.

GEDAI’s weaker performance was particularly evident for cardiac activity, which remained largely detectable in many recordings. Cardiac fields are strong and spatially stable in MEG (Jousmäki & Hari, 1996), and their spatial distributions may overlap with those of cortical sources. This represents a challenge for methods that distinguish artifacts on the basis of their compatibility with a cortical forward model. The relatively weak suppression obtained with GEDAI suggests that cardiac activity can sometimes produce field patterns that are sufficiently compatible with the model to escape rejection. Its performance was more favourable for blink activity, although SSP remained more effective overall.

However, stronger event-locked suppression should not automatically be interpreted as more accurate separation of neural and non-neural activity. SSP is expected to suppress the events used to estimate its projectors, but this suppression may also extend to genuine brain activity sharing similar spatial patterns. The late cardiac-locked response observed in our recordings illustrates this ambiguity. Although attenuated by both methods, it was not completely removed. This activity could reflect residual cardiac contamination, but it may also contain genuine heartbeat-evoked neural responses (Park & Blanke, 2019). Consequently, the suppression of cardiac-locked activity does not necessarily distinguish successful artifact removal from the removal of potentially meaningful physiological responses. The difference between the methods was also apparent in the absolute amplitude of event-locked signals. SSP substantially reduced both cardiac and blink-related field amplitudes, whereas GEDAI left much of their amplitude and waveform in place, indicating substantial residual artifacts in many recordings. The ability of SSP to produce stronger suppression is advantageous when the priority is to minimize physiological contamination, particularly in studies where cardiac or ocular signals may interfere with the analysis. Conversely, GEDAI’s more conservative modification may be preferable when preserving the broader structure of the recorded signal is important, provided that cardiac residuals are checked. Neither approach, however, can guarantee that the remaining activity represents exclusively neural or non-neural sources.

### 4.4 Posterior alpha

Posterior alpha was chosen as it provides a more reliable physiological reference. It is the dominant resting rhythm, its MEG source estimates agree with intracranial recordings (Afnan et al., 2023), and alpha–beta activity carries functional information, from attention (Cona et al., 2020) to cortical inhibition in focal epilepsy (Pellegrino et al., 2021); EEG pipelines are already judged in part by how well they preserve it (Bailey et al., 2023; Hill et al., 2024). SSP reduced posterior alpha power by a median of 1.83 dB and lowered the similarity of alpha topography to the uncleaned data (median correlation 0.851), whereas GEDAI left both nearly unchanged (−0.01 dB; 0.9995). At the source level, SSP reduced alpha power in all 68 cortical parcels and GEDAI in 51 (Supplementary Fig. S9). The reduction of posterior alpha after SSP suggests that its projectors removed components containing physiologically meaningful activity. This is not unexpected given the spatial nature of SSP, but it emphasizes that the attenuation of a physiological rhythm can accompany the suppression of artifacts. At the participant level, GEDAI preserved alpha almost completely in most participants but produced substantial reductions in a minority. This suggests that its effects depend on the characteristics of individual recordings. Conversely, SSP produced a more consistent reduction across participants. Such differences may become particularly important when spectral power is used as an outcome measure in clinical or longitudinal studies, where relatively small changes may be interpreted as markers of disease progression, treatment response or altered cortical physiology (Pellegrino et al., 2018c, 2019a).

The physiological reference provided by posterior alpha is therefore a useful complement to direct measures of artifact suppression, but it cannot independently establish the neural validity of the cleaned recordings: closeness to the input is equally compatible with residual artifact, an ambiguity that the source-level benchmark was designed to address.

### 4.5 Source-level fingerprinting

Fingerprinting relies on neurophysiological profiles that are stable within individuals and distinct between them (da Silva Castanheira et al., 2021, 2024, 2025; Sareen et al., 2021; Colenbier et al., 2023; Amico & Goñi, 2018), and gives outcomes that do not depend on similarity to the uncleaned data. The comparison between spectral and connectivity fingerprints revealed that cleaning can affect different representations of brain activity in different ways. For regional power spectra, both methods improved identification relative to the uncleaned data, and their identification accuracy was statistically comparable. SSP produced slightly higher spectral differentiability than GEDAI, although this did not translate into a significant advantage in identification accuracy. This is an interesting result considering the substantially different effects of the two methods on absolute spectral power.

Identification relies on correlations between regional spectra, which are largely insensitive to attenuation that is similar across regions and segments, such as the broadband loss produced by SSP; and because both segments of a recording are cleaned in the same way, only components that vary within a recording, such as transient slow artifacts, lower self-similarity, consistent with the largest gains in the delta and theta bands. The original OMEGA study, which used SSP, likewise found spectral fingerprints to be unrelated to the amplitude of cardiac, ocular and head-movement artifacts (da Silva Castanheira et al., 2021). Spectral fingerprinting is therefore robust to the choice of cleaning method, but for the same reason it is blind to the spectral distortions described in Section 4.2.

The results were different for beta-band amplitude envelope connectivity. With orthogonalized AEC, GEDAI preserved individual identifiability, whereas SSP produced a marked reduction in both differentiability and identification accuracy. This difference was accompanied by lower self-similarity and substantially lower connectivity strength after SSP. Thus, although both methods improved spectral identification, their effects on the reproducibility of functional connectivity were markedly different. The independent WAND cohort replicated this pattern: with orthogonalized beta AEC, identification accuracy was 96.3% after GEDAI and 59.1% after SSP, whereas spectral accuracy was similar (93.0% and 89.9%). Because in OMEGA the same SSP-cleaned recordings were identified in 94.5% of cases with non-orthogonalized AEC (97.0% in WAND; Section 4.6), SSP did not erase individual connectivity structure; rather, the part of it that survives the removal of zero-lag coupling became less reproducible. These findings are relevant because beta-band AEC is widely used to investigate resting-state functional networks and has demonstrated good reliability in MEG (Brookes et al., 2011; Colclough et al., 2016; Hipp et al., 2012). Connectivity estimates are increasingly used to characterize the effects of environmental exposure, brain stimulation and neurological conditions (Pellegrino et al., 2018a, 2022; Pinardi et al., 2023; Schuler et al., 2023; Masina et al., 2022; Aydin et al., 2020; Salvatici et al., 2024). If cleaning substantially changes the strength and reproducibility of connectivity patterns, it may influence the sensitivity of these analyses to relatively subtle physiological effects. The difference observed here therefore suggests that the consequences of artifact removal deserve particular attention in studies using source-level functional connectivity, even when other measures of signal quality appear satisfactory. Nevertheless, the advantage of GEDAI in connectivity fingerprinting should be interpreted with caution. Higher identifiability does not necessarily indicate more accurate estimation of functional interactions, which ultimately requires validation against independent recordings such as intracranial EEG (Afnan et al., 2025). Stable residual artifacts, anatomical characteristics and source leakage may all contribute to individual-specific connectivity patterns (Sareen et al., 2021; Miljevic et al., 2025; Schelfhout et al., 2026). The preservation of a fingerprint can therefore reflect the retention of meaningful neural organization, but it can also reflect the retention of stable non-neural or spatially mixed contributions. The comparison between orthogonalized and non-orthogonalized AEC provides an important perspective on this issue.

### 4.6 Orthogonalization, volume conduction and the anatomical contribution to functional fingerprints

The dependence of the method difference on orthogonalization is a central observation of this study. Orthogonalization is commonly used to reduce spurious correlations arising from source leakage and volume conduction (Brookes et al., 2012; Colclough et al., 2015; Hipp et al., 2012). In our data, omitting orthogonalization substantially increased identification accuracy for both methods. In particular, accuracy after SSP increased from 54.9% with orthogonalized AEC to 94.5% with non-orthogonalized AEC. For GEDAI, the corresponding increase was smaller, from 88.5% to 93.1%. WAND showed the same pattern: accuracy after GEDAI was 96.3% with and 99.1% without orthogonalization, whereas after SSP it was 59.1% and 97.0%. In both cohorts, without orthogonalization the difference in identification accuracy between the two cleaning methods was no longer statistically significant. The ordering of differentiability also reversed, with SSP showing higher Dself than GEDAI (significantly so in OMEGA). These results demonstrate that the apparent advantage of one cleaning method over the other depends strongly on the connectivity estimator. The higher identifiability obtained without orthogonalization is consistent with previous findings showing that leakage correction reduces the individual specificity of functional connectivity fingerprints (Sareen et al., 2021), and with evidence that the individual head model itself contributes to MEG connectivity fingerprinting (Schelfhout et al., 2026). However, it would be misleading to conclude that the higher identification accuracy obtained without orthogonalization is necessarily a better representation of functional organization. Orthogonalization removes a component of the observed relationships that may be artifactual, but it can also attenuate genuine interactions, particularly those involving zero-lag or near-zero-lag coupling (Palva et al., 2018).

The interaction between orthogonalization and cleaning is particularly noteworthy. The difference between GEDAI and SSP was pronounced after orthogonalization but largely disappeared without it. This suggests that the two methods do not simply differ in the amount of connectivity information they preserve; rather, they may affect different components of the reconstructed signals, with consequences that depend on how connectivity is estimated. One possibility is that SSP alters the relative spatial contributions of reconstructed sources and reduces the signal-to-noise ratio of the beta-band envelopes, making the resulting estimates particularly sensitive to orthogonalization. GEDAI may preserve more of the spatial and temporal information needed for the estimation of leakage-corrected connectivity. A second, not mutually exclusive, possibility concerns spatial structure shared within a recording. SSP projectors were estimated separately for each recording and applied to both of its segments and to the corresponding imaging kernel, so their imprint on the spatial mixing of reconstructed sources was shared by the two segments and by no other recording. Non-orthogonalized AEC, which is dominated by zero-lag coupling, is the measure most likely to capture such shared spatial structure, and this may contribute to the high identification after SSP without orthogonalization. These interpretations remain hypothetical, however, because the present analyses cannot identify the precise signal components responsible for the interaction.

The result also raises a broader question about the relationship between individual anatomy and functional connectivity. The structural organization of the brain constrains its functional organization through anatomical connections, cortical geometry and the spatial distribution of neural populations (Honey et al., 2009; Pang et al., 2023), and in M/EEG cortical thickness has been linked to gamma synchrony and to the spread of large-scale activity (Schuler et al., 2022; Duma et al., 2024a). At the same time, individual anatomical characteristics influence the forward solution and the spatial mixing of signals during source reconstruction. Consequently, the connectivity pattern estimated from MEG reflects not only functional interactions but also the relationship between neural activity and the anatomical configuration of each participant (Schelfhout et al., 2026). This consideration may be particularly important for individual connectomes. The distinctiveness of functional connectivity patterns is often interpreted as evidence that individuals possess characteristic patterns of functional organization. However, part of this individual specificity may arise from stable anatomical characteristics that influence the reconstruction and spatial relationships of regional signals. Non-orthogonalized AEC may retain some of these contributions, helping to explain its high individual identifiability. Orthogonalization reduces some of the effects of spatial mixing and, in doing so, may also remove part of the information associated with individual anatomical characteristics. Our findings therefore suggest that the relationship between functional connectivity and individual anatomy deserves greater consideration in MEG research. Individual MRI-derived head models are generally used to improve source localization and account for interindividual differences in head geometry and cortical anatomy (Hedrich et al., 2017; Pellegrino et al., 2016, 2018b, 2020a). Their relevance may extend beyond the localization of neural generators: anatomical differences can also influence the spatial relationships between reconstructed sources and, consequently, the estimation of functional connectivity. This reinforces the importance of using individual anatomical information when investigating individual differences in brain network organization, rather than assuming that source reconstruction removes the influence of anatomy on functional estimates.

### 4.7 Operator independence and practical implications

GEDAI ran on all 821 recordings without auxiliary channels, event detection or operator input, using only the individual head model that MEG source imaging requires anyway (Hedrich et al., 2017; Pellegrino et al., 2016). The SSP benchmark, although automated, could not build a cardiac projector in 31 recordings (3.8%) or a blink projector in 126 (15.3%), and its bands and windows are fixed choices. Operator independence is most valuable for large, multisite datasets and for clinical recordings, in which auxiliary channels are often missing or unreliable. Given its weaker cardiac suppression, a practical option, to be tested, is to combine GEDAI with a targeted cardiac step where an ECG channel is available.

### 4.8 Limitations

Some limitations should be considered here. First, the absence of a clean reference recording prevents us from determining directly which method provides the most accurate representation of neural activity. Our measures quantify signal modification, artifact suppression and individual identifiability, but none constitutes direct ground truth for neural signal preservation, a limitation shared by comparisons of cleaning pipelines on real recordings (Bertazzoli et al., 2021; Miljevic et al., 2025; Tuomaala et al., 2025). Second, event-locked suppression may favour SSP because the detected cardiac and blink events largely overlapped those used to estimate its projectors. The accuracy of event detection could not be independently assessed. Third, each method was evaluated in a single configuration, and the sensor-space analyses were run on one dataset. The fingerprinting comparison was reproduced in the independent WAND cohort; moreover, both datasets were acquired with CTF systems, and relative performance may differ with other acquisition systems, artifact profiles and parameter settings. Fourth, the source-level analysis used one inverse method, one parcellation and one connectivity measure in one band, choices that can change connectivity estimates (Brkić et al., 2023); other connectivity measures, aperiodic parameters (Donoghue et al., 2020; Wilson et al., 2022) and downstream prediction remain to be tested. Moreover, fingerprinting was assessed between two segments of the same recording rather than across independent sessions, so it cannot separate individual brain organization from spatial structure shared within a recording, such as recording-specific projectors (Section 4.6). This limits the interpretation of identifiability but not the comparison between methods, which were applied to the same segments; our aim was to compare cleaning methods, not to establish long-term identifiability. Future studies could investigate these questions using simulations and phantom recordings, where the underlying sources are known (Hedrich et al., 2017; Kandemir et al., 2020), alongside empirical longitudinal resting-state data.

### 4.9 Conclusions and implications

Overall, our findings show that automated MEG cleaning involves a trade-off between artifact suppression and preservation of signal features relevant to downstream analyses. SSP provides stronger suppression of cardiac and blink activity, whereas GEDAI produces less overall signal modification and better preserves posterior alpha activity and the individual information captured by orthogonalized functional connectivity, an advantage that was replicated in an independent cohort. GEDAI is therefore a simpler, operator-independent alternative to SSP with at least comparable performance for cleaning resting-state MEG, particularly for spectral and connectivity analyses, provided that cardiac residuals are checked, whereas SSP remains preferable when maximal suppression of cardiac and ocular activity is the priority. More broadly, these results highlight that preprocessing choices can influence not only the quality of MEG recordings but also the functional organization inferred from them. In particular, the sensitivity of connectivity fingerprints to orthogonalization underscores the need to account for volume conduction, source leakage and individual anatomy when interpreting source-level functional connectivity, and to report, and ideally vary, the cleaning method and the connectivity estimator together. Evaluating cleaning methods through both signal-level measures and downstream analyses is therefore essential to support robust and reproducible MEG research, particularly in large-scale studies.

