## Supplementary material for "A large-scale paired comparison of signal-space projection and GEDAI for resting-state MEG denoising": suppl

#### Contents

- Supplementary Methods S1. SSP projector composition
- Supplementary Methods S2. Stored event labels and evaluation
- Supplementary Methods S3. GEDAI artifact identity error thresholds
- Supplementary Methods S4. Independent cohort: within-recording fingerprinting in WAND
- Supplementary Table S1. Paired comparison of SSP and GEDAI
- Supplementary Table S2. Posterior alpha outcomes
- Supplementary Table S3. Source-level fingerprinting: SSP − GEDAI and post hoc comparisons with the uncleaned data
- Supplementary Table S4. Fingerprinting in the independent WAND cohort
- Supplementary Table S5. Sensitivity analyses (baseline rest only; artifact identity outliers)
- Supplementary Figures S1–S9

### Supplementary Methods

#### S1. SSP projector composition

Across the 821 recordings, the SSP branch produced 2,981 active projector entries. Every entry selected exactly one principal component, and all were marked active by Brainstorm (none was marked as rejected). The number of active projector categories per recording was four in 539 recordings, three in 262, two in 19 and one in one recording. These are counts of selected components, not the measured numerical rank of the combined projection operator, which was not computed. The high-frequency (40–240 Hz) projector was accepted in all recordings. The other categories were skipped for too few events or samples (cardiac 18 recordings, blink 22, low frequency 68), insufficient data (3, 94 and 77), no confirmed channel (cardiac 5, blink 4) or no events or a recording too short (5, 6 and 1).

#### S2. Stored event labels and evaluation

Event-locked suppression was evaluated on all stored point events whose label contained ECG, cardiac or blink. Across recordings, the label cardiac occurred 253,303 times in 816 recordings and cardiac_rm 23,057 times in 767 recordings; numbered variants (cardiac2 to cardiac38) also occurred. The label blink occurred 42,075 times in 815 recordings, with variants blink2 to blink13. These are counts of stored labels; the numbers of events actually evaluated are lower because events were rounded to samples, deduplicated and required a full epoch within the recording. The variants are created by the detector, and we do not assign a physiological meaning to each suffix. Because SSP projectors were estimated from a subset of the same detections (eligible events in the first detected group, outside bad segments, with cardiac events overlapping blinks removed), the evaluation is not independent of SSP estimation.

#### S3. GEDAI artifact identity error thresholds

The artifact identity error ‖(B − G) − A‖_F_ / ‖B − G‖_F_ exceeded 0.05 in 32 recordings (24 participants), 0.1 in 5 recordings (4 participants) and 0.5 in 2 recordings (2 participants). In the two recordings with an error of 1, GEDAI had left the data almost unchanged, so the denominator was close to zero. Excluding the recordings above 0.05 left 789 recordings (370 participants) for spectral and signal outcomes, 784 (368) for cardiac suppression and 783 (368) for blink suppression (Table S5). Results at the 0.1 and 0.5 thresholds were similar. These exclusions are a post hoc sensitivity analysis and not quality-control criteria.

#### S4. Independent cohort: within-recording fingerprinting in WAND

To test whether the fingerprinting results generalized beyond OMEGA, we repeated both cleaning branches and the fingerprinting analysis in the Welsh Advanced Neuroimaging Database (WAND; McNabb et al., 2025), which includes multimodal data from 170 healthy adults aged 18–63 years. Its MEG protocol included 10 min of resting-state recording on a 275-channel CTF system sampled at 1,200 Hz. Of the 166 participants with a resting-state MEG recording and an individual structural MRI, two were excluded because MEG–MRI coregistration problems prevented forward modelling, leaving 164 participants with one recording each. SSP and GEDAI were applied to the same 164 recordings, so the comparison between methods is paired, as in OMEGA.

Processing followed the main analysis (Sections 2.2, 2.4 and 2.5.2 of the main text) with the following differences. In Brainstorm (version 3.261030), we applied third-order CTF compensation, notch filters at 50 Hz and its harmonics below the Nyquist frequency of the acquisition, a 0.3-Hz high-pass filter and resampling to 512 Hz. GEDAI was run with the same settings as in OMEGA (automatic SENSAI threshold, 12-cycle epochs, individual head model as reference, epoch and channel rejection disabled). SSP followed the OMEGA procedure (Section 2.3 of the main text), with the first component selected for each eligible cardiac, blink, low-frequency (1–7 Hz) and high-frequency (40–240 Hz) projector, and its inverse kernels were computed with the projectors applied. Cortical activity was estimated with fixed-orientation, unscaled dSPM kernels from individual overlapping-spheres forward models, with depth weighting and an SNR parameter of 3; the noise covariance was the identity matrix, whereas an empty-room noise covariance was used in OMEGA.

After discarding the first 5 s, we took two consecutive, non-overlapping 120-s segments from each recording and summarized source activity within the 68 Desikan–Killiany parcels with Brainstorm’s individual PCA method. Spectral fingerprints were parcelwise Welch spectra (2-s windows, 50% overlap) for broadband (0–150 Hz) and the six frequency bands of the main analysis. Beta-band (13–30 Hz) AEC fingerprints were computed with and without orthogonalization on the same parcel time series (2,278 unique edges). Identification accuracy and D_self_ were computed as in the main analysis and averaged across both matching directions; with one recording per participant, chance level was 1/164 (0.61%). SSP and GEDAI were compared within each fingerprint with two-sided paired Wilcoxon signed-rank tests, Holm-adjusted across the nine fingerprints and the two outcomes, accuracy and D_self_, and with 95% percentile bootstrap confidence intervals for the mean paired difference, SSP − GEDAI (10,000 participant resamples).

Broadband PSD identified 295 of 328 directional queries (89.9%) after SSP and 305 (93.0%) after GEDAI (SSP − GEDAI −3.05 percentage points, 95% CI −8.23 to 1.83, Holm-adjusted p = 0.794); mean D_self_ was 2.66 and 2.60, respectively (0.06, 95% CI −0.14 to 0.25, Holm-adjusted p = 0.065; Supplementary Table S4). No accuracy difference for the band-limited spectra survived correction, whereas SSP yielded higher D_self_ for delta, theta, alpha, beta and gamma PSD (all Holm-adjusted p < 0.001). With orthogonalized beta AEC, SSP identified 194 queries (59.1%) and GEDAI 316 (96.3%; −37.20 percentage points, 95% CI −44.21 to −30.18), and mean D_self_ was 2.67 and 4.14 (−1.48, 95% CI −1.80 to −1.15; both Holm-adjusted p < 0.001); same-participant similarity was lower after SSP (0.467 versus 0.772). Without orthogonalization, SSP identified 318 queries (97.0%) and GEDAI 325 (99.1%; Holm-adjusted p = 0.625), and mean D_self_ was 4.53 and 4.27 (Holm-adjusted p = 1.000; Fig. S8). As in OMEGA, identification reflects stability within one recording, and accuracy across independently acquired sessions may be lower; these exploratory comparisons do not test a method-by-orthogonalization interaction.

Reference: McNabb, C. B., Driver, I. D., Hyde, V., et al. (2025). WAND: A multi-modal dataset integrating advanced MRI, MEG, and TMS for multi-scale brain analysis. Scientific Data, 12(1), 220. https://doi.org/10.1038/s41597-024-04154-7

### Supplementary Tables

**Supplementary Table S1.** Paired comparison of SSP and GEDAI, equal-weight participant means (13 main outcomes).

| **Outcome** | **Rec. / part.** | **SSP median** | **GEDAI median** | **Mean d [95% CI]** | **Median d [95% CI]** | **d_z_** | **% d > 0** | **p (Holm)** |
| --- | --- | --- | --- | --- | --- | --- | --- | --- |
| Cardiac (ECG) suppression, dB | 816 / 375 | 7.44 | 0.98 | 3.77 [3.09, 4.41] | 5.09 [4.77, 5.43] | 0.58 | 87.2 | < 0.001 |
| Blink suppression, dB | 815 / 376 | 10.18 | 5.86 | 3.11 [2.48, 3.73] | 2.71 [2.23, 3.08] | 0.51 | 83.5 | < 0.001 |
| Broadband 1–240 Hz, dB | 821 / 377 | −2.30 | −0.29 | −1.47 [−1.66, −1.24] | −1.79 [−1.88, −1.71] | −0.70 | 6.4 | < 0.001 |
| Delta 1–4 Hz, dB | 821 / 377 | −3.19 | −0.72 | −1.60 [−1.90, −1.28] | −2.25 [−2.33, −2.14] | −0.52 | 10.3 | < 0.001 |
| Theta 4–8 Hz, dB | 821 / 377 | −2.46 | −0.10 | −1.63 [−1.87, −1.36] | −2.14 [−2.22, −2.02] | −0.65 | 7.2 | < 0.001 |
| Alpha 8–13 Hz, dB | 821 / 377 | −2.06 | −0.02 | −1.73 [−1.86, −1.58] | −1.85 [−1.91, −1.75] | −1.25 | 4.0 | < 0.001 |
| Beta 13–30 Hz, dB | 821 / 377 | −2.06 | −0.02 | −1.83 [−1.89, −1.76] | −1.85 [−1.92, −1.79] | −2.85 | 1.3 | < 0.001 |
| 30–40 Hz, dB | 821 / 377 | −1.67 | −0.05 | −1.52 [−1.57, −1.47] | −1.51 [−1.56, −1.47] | −2.84 | 0.8 | < 0.001 |
| 40–80 Hz, dB | 821 / 377 | −1.39 | −0.20 | −1.08 [−1.13, −1.03] | −1.09 [−1.13, −1.04] | −2.14 | 2.4 | < 0.001 |
| 80–150 Hz, dB | 821 / 377 | −1.03 | −0.47 | −0.54 [−0.60, −0.48] | −0.51 [−0.56, −0.47] | −0.92 | 10.6 | < 0.001 |
| 150–240 Hz, dB | 821 / 377 | −0.87 | −0.47 | −0.45 [−0.50, −0.39] | −0.38 [−0.43, −0.33] | −0.83 | 14.1 | < 0.001 |
| Removed-signal energy, % | 821 / 377 | 52.85 | 23.50 | 22.61 [20.46, 24.75] | 25.98 [23.92, 28.01] | 1.07 | 80.9 | < 0.001 |
| Mean sensor correlation | 821 / 377 | 0.721 | 0.909 | −0.150 [−0.161, −0.139] | −0.168 [−0.176, −0.160] | −1.37 | 8.5 | < 0.001 |

Rec. / part., recordings / participants with finite values for both methods. SSP and GEDAI columns are medians across participant means. d = SSP − GEDAI per participant; mean and median of d with 95% percentile bootstrap CIs (10,000 participant resamples); dz, mean(d)/SD(d); % d > 0, participants with a larger value under SSP. Suppression: positive values indicate artifact reduction. Spectral change: negative values indicate attenuation (median across sensors of 10 log10(cleaned/uncleaned), per recording). Removed-signal energy differences are in percentage points. p, two-sided Wilcoxon signed-rank test, Holm-corrected across the 13 outcomes.

**Supplementary Table S2.** Posterior alpha outcomes (821 recordings, 377 participants).

| **Outcome** | **Rec. / part.** | **SSP median** | **GEDAI median** | **Mean d [95% CI]** | **Median d [95% CI]** | **d_z_** | **% d > 0** | **p (Holm)** |
| --- | --- | --- | --- | --- | --- | --- | --- | --- |
| Posterior alpha power change, dB | 821 / 377 | −1.83 | −0.01 | −1.63 [−1.76, −1.49] | −1.56 [−1.69, −1.48] | −1.21 | 3.7 | < 0.001 |
| Posterior relative alpha change, pp | 821 / 377 | 0.74 | 0.64 | −1.72 [−2.26, −1.24] | −0.30 [−0.58, −0.18] | −0.34 | 39.0 | < 0.001 |
| Alpha topography correlation | 821 / 377 | 0.851 | 1.000 | −0.083 [−0.101, −0.064] | −0.106 [−0.113, −0.094] | −0.45 | 8.8 | < 0.001 |

Conventions as in Supplementary Table S1. Holm correction across these three outcomes. pp, percentage points. Relative alpha depends on attenuation of the 1–40 Hz denominator and is not interpreted as a main endpoint.

**Supplementary Table S3.** Source-level fingerprinting: SSP − GEDAI comparisons and post hoc comparisons with the uncleaned data (777 recordings, 358 participants).

|  | | **Condition, mean (median)** | | | **SSP − GEDAI** | | | **Friedman (post hoc)** | | **SSP − uncleaned (post hoc)** | | | **GEDAI − uncleaned (post hoc)** | | |
| --- | --- | --- | --- | --- | --- | --- | --- | --- | --- | --- | --- | --- | --- | --- | --- |
| **Outcome** | **Family** | **Uncleaned** | **SSP** | **GEDAI** | **Difference [95% CI]** | ***d*_z_** | **p (Holm)** | **χ²(2) (W)** | **p (Holm)** | **Difference [95% CI]** | ***d*_z_** | **p (Holm)** | **Difference [95% CI]** | ***d*_z_** | **p (Holm)** |
| Broadband PSD D_self_ | Primary | 2.17 (1.76) | 2.96 (2.84) | 2.70 (2.51) | 0.25 [0.14, 0.37] | 0.22 | < 0.001 | 201.7 (0.282) | < 0.001 | 0.79 [0.64, 0.93] | 0.56 | < 0.001 | 0.53 [0.39, 0.67] | 0.39 | < 0.001 |
| Beta AEC D_self_ | Primary | 3.92 (3.76) | 2.99 (2.65) | 3.87 (3.77) | −0.88 [−1.07, −0.68] | −0.47 | < 0.001 | 167.6 (0.234) | < 0.001 | −0.93 [−1.12, −0.75] | −0.52 | < 0.001 | −0.05 [−0.17, 0.06] | −0.04 | 0.961 |
| Broadband PSD accuracy, % | Secondary | 64.0 (66.7) | 77.4 (100.0) | 78.6 (100.0) | −1.2 [−5.1, 2.7] | −0.03 | 0.877 | 94.6 (0.132) | < 0.001 | 13.4 [9.4, 17.4] | 0.35 | < 0.001 | 14.6 [11.2, 18.0] | 0.44 | < 0.001 |
| Beta AEC accuracy, % | Secondary | 83.5 (100.0) | 54.9 (50.0) | 88.5 (100.0) | −33.6 [−37.9, −29.1] | −0.80 | < 0.001 | 196.5 (0.274) | < 0.001 | −28.6 [−33.1, −24.2] | −0.66 | < 0.001 | 5.0 [2.7, 7.3] | 0.23 | < 0.001 |
| Delta PSD D_self_ | Supplementary | 2.02 (1.61) | 2.67 (2.54) | 2.51 (2.35) | 0.16 [0.04, 0.28] | 0.13 | 0.095 | 186.2 (0.260) | < 0.001 | 0.65 [0.51, 0.79] | 0.48 | < 0.001 | 0.49 [0.37, 0.60] | 0.44 | < 0.001 |
| Theta PSD D_self_ | Supplementary | 2.93 (2.73) | 3.51 (3.35) | 3.38 (3.23) | 0.13 [0.04, 0.22] | 0.15 | 0.033 | 97.8 (0.137) | < 0.001 | 0.58 [0.45, 0.71] | 0.47 | < 0.001 | 0.45 [0.33, 0.57] | 0.39 | < 0.001 |
| Alpha PSD D_self_ | Supplementary | 3.63 (3.47) | 3.64 (3.46) | 3.59 (3.42) | 0.05 [−0.02, 0.12] | 0.07 | 1.000 | 23.7 (0.033) | < 0.001 | 0.01 [−0.06, 0.08] | 0.02 | 0.829 | −0.04 [−0.09, 0.02] | −0.07 | 0.003 |
| Beta PSD D_self_ | Supplementary | 3.05 (2.85) | 3.23 (2.99) | 3.08 (2.87) | 0.14 [0.06, 0.23] | 0.17 | 0.042 | 10.6 (0.015) | 0.007 | 0.18 [0.08, 0.27] | 0.20 | 0.013 | 0.03 [−0.03, 0.10] | 0.05 | 0.829 |
| Gamma PSD D_self_ | Supplementary | 2.71 (2.60) | 2.68 (2.57) | 2.70 (2.52) | −0.02 [−0.08, 0.04] | −0.03 | 1.000 | 11.2 (0.016) | 0.007 | −0.03 [−0.09, 0.03] | −0.05 | 0.095 | −0.01 [−0.06, 0.04] | −0.02 | 0.095 |
| High-gamma PSD D_self_ | Supplementary | 2.27 (2.06) | 2.21 (1.96) | 2.21 (1.86) | −0.00 [−0.06, 0.06] | −0.01 | 1.000 | 20.0 (0.028) | < 0.001 | −0.06 [−0.12, 0.00] | −0.10 | 0.075 | −0.06 [−0.13, 0.01] | −0.09 | 0.169 |
| Beta AEC mean strength | Exploratory | 0.090 (0.074) | 0.041 (0.033) | 0.073 (0.064) | −0.033 [−0.037, −0.028] | −0.76 | < 0.001 | 505.5 (0.706) | < 0.001 | −0.049 [−0.055, −0.044] | −1.01 | < 0.001 | −0.017 [−0.022, −0.012] | −0.37 | < 0.001 |
| Beta AEC median strength | Exploratory | 0.067 (0.054) | 0.035 (0.027) | 0.052 (0.047) | −0.018 [−0.020, −0.015] | −0.62 | < 0.001 | 499.3 (0.697) | < 0.001 | −0.032 [−0.036, −0.028] | −0.85 | < 0.001 | −0.015 [−0.019, −0.010] | −0.33 | < 0.001 |
| Broadband PSD self-similarity | Descriptive | 0.931 (0.963) | 0.920 (0.953) | 0.950 (0.964) | −0.030 [−0.040, −0.021] | −0.32 | – | – | – | – | – | – | – | – | – |
| Broadband PSD other-similarity | Descriptive | 0.621 (0.650) | 0.497 (0.508) | 0.639 (0.661) | −0.143 [−0.151, −0.135] | −1.87 | – | – | – | – | – | – | – | – | – |
| Beta AEC self-similarity | Descriptive | 0.770 (0.809) | 0.501 (0.519) | 0.776 (0.811) | −0.275 [−0.298, −0.253] | −1.26 | – | – | – | – | – | – | – | – | – |
| Beta AEC other-similarity | Descriptive | 0.280 (0.301) | 0.162 (0.176) | 0.286 (0.305) | −0.124 [−0.134, −0.113] | −1.21 | – | – | – | – | – | – | – | – | – |

Condition columns give the mean (median) of participant averages. Differences are mean paired differences with 95% percentile bootstrap CIs (10,000 participant resamples) and *d*_z_; p, two-sided Wilcoxon signed-rank test. SSP − GEDAI p-values are Holm-corrected within each family (primary, 2 tests; secondary, 2; supplementary, 6; exploratory, 2). Descriptive outcomes were not tested; their CIs are unadjusted. The 18 band-wise descriptive outcomes (accuracy, self- and other-similarity) are not shown. The post hoc columns were added after inspection of the SSP − GEDAI results; they were run for every outcome irrespective of the omnibus result and do not replace the SSP − GEDAI p-values. Friedman tests across the uncleaned data, SSP and GEDAI are Holm-corrected across the 12 tested outcomes (W, Kendall’s coefficient of concordance); contrasts with the uncleaned data are Holm-corrected across all 24 contrasts. The Wilcoxon test and the bootstrap CI for the mean address different estimands and can disagree when differences are skewed (e.g., alpha D_self_, GEDAI − uncleaned). CIs are not adjusted for multiplicity; non-significance does not establish equivalence. Accuracy is bidirectional exact-recording identification in percent (differences in percentage points; chance 0.13%). D_self_, differentiability; PSD, regional power spectral density; AEC, orthogonalized amplitude envelope correlation (beta, 13–30 Hz).

**Supplementary Table S4.** Within-recording fingerprinting in the independent WAND cohort after SSP and GEDAI (164 participants, one recording each).

| **Fingerprint** | **Accuracy SSP (%)** | **Accuracy GEDAI (%)** | **p (Holm)** | **D_self_ SSP** | **D_self_ GEDAI** | **p (Holm)** |
| --- | --- | --- | --- | --- | --- | --- |
| Broadband PSD (0–150 Hz) | 89.9 | 93.0 | 0.794 | 2.66 | 2.60 | 0.065 |
| Delta PSD (1–4 Hz) | 88.1 | 94.2 | 0.216 | 2.49 | 2.13 | < 0.001 |
| Theta PSD (4–8 Hz) | 96.0 | 99.4 | 0.219 | 3.17 | 2.66 | < 0.001 |
| Alpha PSD (8–13 Hz) | 99.4 | 100.0 | 1.000 | 3.60 | 3.23 | < 0.001 |
| Beta PSD (13–30 Hz) | 97.6 | 100.0 | 0.438 | 3.03 | 2.63 | < 0.001 |
| Gamma PSD (30–50 Hz) | 96.3 | 98.5 | 0.625 | 2.68 | 2.28 | < 0.001 |
| High-gamma PSD (50–150 Hz) | 91.5 | 96.6 | 0.160 | 2.28 | 2.17 | 0.536 |
| Beta AEC, orthogonalized | 59.1 | 96.3 | < 0.001 | 2.67 | 4.14 | < 0.001 |
| Beta AEC, non-orthogonalized | 97.0 | 99.1 | 0.625 | 4.53 | 4.27 | 1.000 |

Accuracy, bidirectional identification accuracy over 328 directional queries per method (chance 0.61%). D_self_, mean differentiability across participants. p, two-sided paired Wilcoxon signed-rank test of SSP versus GEDAI, Holm-adjusted across the 18 tests (nine fingerprints, two outcomes). Mean paired differences (SSP − GEDAI) with 95% percentile bootstrap CIs (10,000 participant resamples) for the displayed fingerprints are given in Supplementary Section S4. No ties occurred.

**Supplementary Table S5.** Sensitivity analyses of the 13 main sensor-space outcomes: mean paired difference SSP − GEDAI [95% CI].

| **Outcome** | **All recordings (821 / 377)** | **Baseline rest only (659 / 376)** | **Identity error ≤ 0.05 (789 / 370)** |
| --- | --- | --- | --- |
| Cardiac (ECG) suppression, dB | 3.77 [3.09, 4.41] | 3.71 [3.02, 4.35] | 3.71 [3.04, 4.33] |
| Blink suppression, dB | 3.11 [2.48, 3.73] | 2.97 [2.33, 3.58] | 3.04 [2.39, 3.65] |
| Broadband 1–240 Hz, dB | −1.47 [−1.66, −1.24] | −1.45 [−1.65, −1.22] | −1.46 [−1.66, −1.23] |
| Delta 1–4 Hz, dB | −1.60 [−1.90, −1.28] | −1.56 [−1.86, −1.23] | −1.58 [−1.89, −1.26] |
| Theta 4–8 Hz, dB | −1.63 [−1.87, −1.36] | −1.62 [−1.86, −1.35] | −1.62 [−1.87, −1.35] |
| Alpha 8–13 Hz, dB | −1.73 [−1.86, −1.58] | −1.72 [−1.85, −1.57] | −1.72 [−1.86, −1.57] |
| Beta 13–30 Hz, dB | −1.83 [−1.89, −1.76] | −1.82 [−1.89, −1.75] | −1.83 [−1.89, −1.76] |
| 30–40 Hz, dB | −1.52 [−1.57, −1.47] | −1.51 [−1.56, −1.45] | −1.52 [−1.58, −1.47] |
| 40–80 Hz, dB | −1.08 [−1.13, −1.03] | −1.06 [−1.11, −1.01] | −1.09 [−1.14, −1.04] |
| 80–150 Hz, dB | −0.54 [−0.60, −0.48] | −0.52 [−0.59, −0.46] | −0.54 [−0.60, −0.49] |
| 150–240 Hz, dB | −0.45 [−0.50, −0.39] | −0.43 [−0.49, −0.38] | −0.45 [−0.50, −0.40] |
| Removed-signal energy, % | 22.61 [20.46, 24.75] | 21.98 [19.72, 24.09] | 22.96 [20.78, 25.09] |
| Mean sensor correlation | −0.150 [−0.161, −0.139] | −0.147 [−0.159, −0.136] | −0.151 [−0.162, −0.139] |

Column headers give recordings / participants; event-locked outcomes had fewer evaluable recordings (baseline rest only, 654 / 374 cardiac and 654 / 375 blink; identity error ≤ 0.05, 784 / 368 and 783 / 368). Baseline rest only excludes restaftertask and restaftersleep recordings; the identity-error analysis excludes the 32 recordings (24 participants) with GEDAI artifact identity error above 0.05 (Supplementary Section S3). Conventions as in Supplementary Table S1. In both analyses every difference kept its direction and had Holm-adjusted p < 0.001. Results at identity-error thresholds of 0.1 and 0.5 were similar. Post hoc sensitivity analyses, not quality-control criteria.

### Supplementary Figures

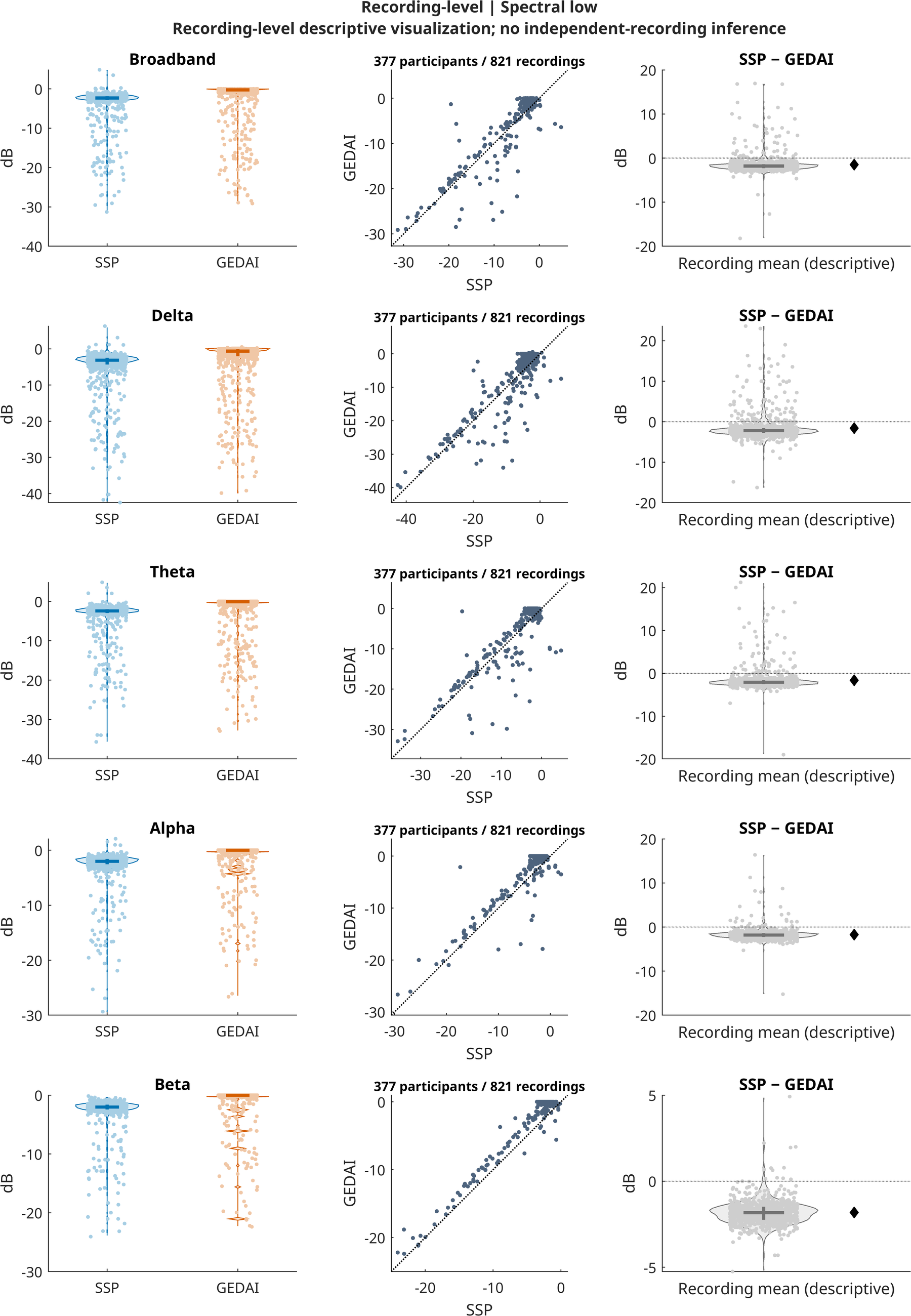

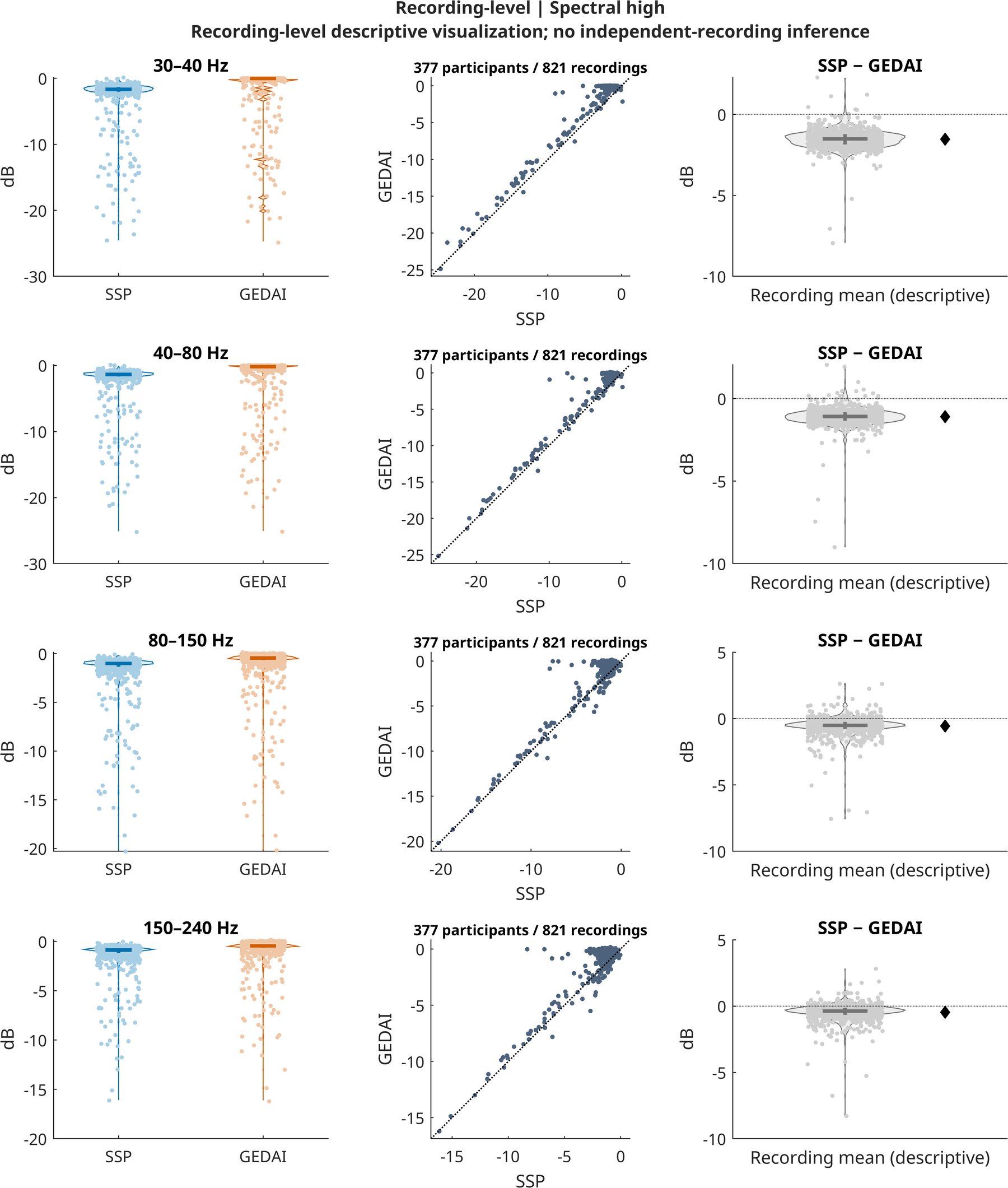

**Figure S1.** Spectral change in individual recordings (821 recordings, 377 participants): (A) broadband and delta to beta, (B) 30–40 to 150–240 Hz. Layout as in Figure 4 of the main text, but each point is one recording; the diamond shows the recording mean. Descriptive only: recordings are not independent, and no recording-level inference was made.

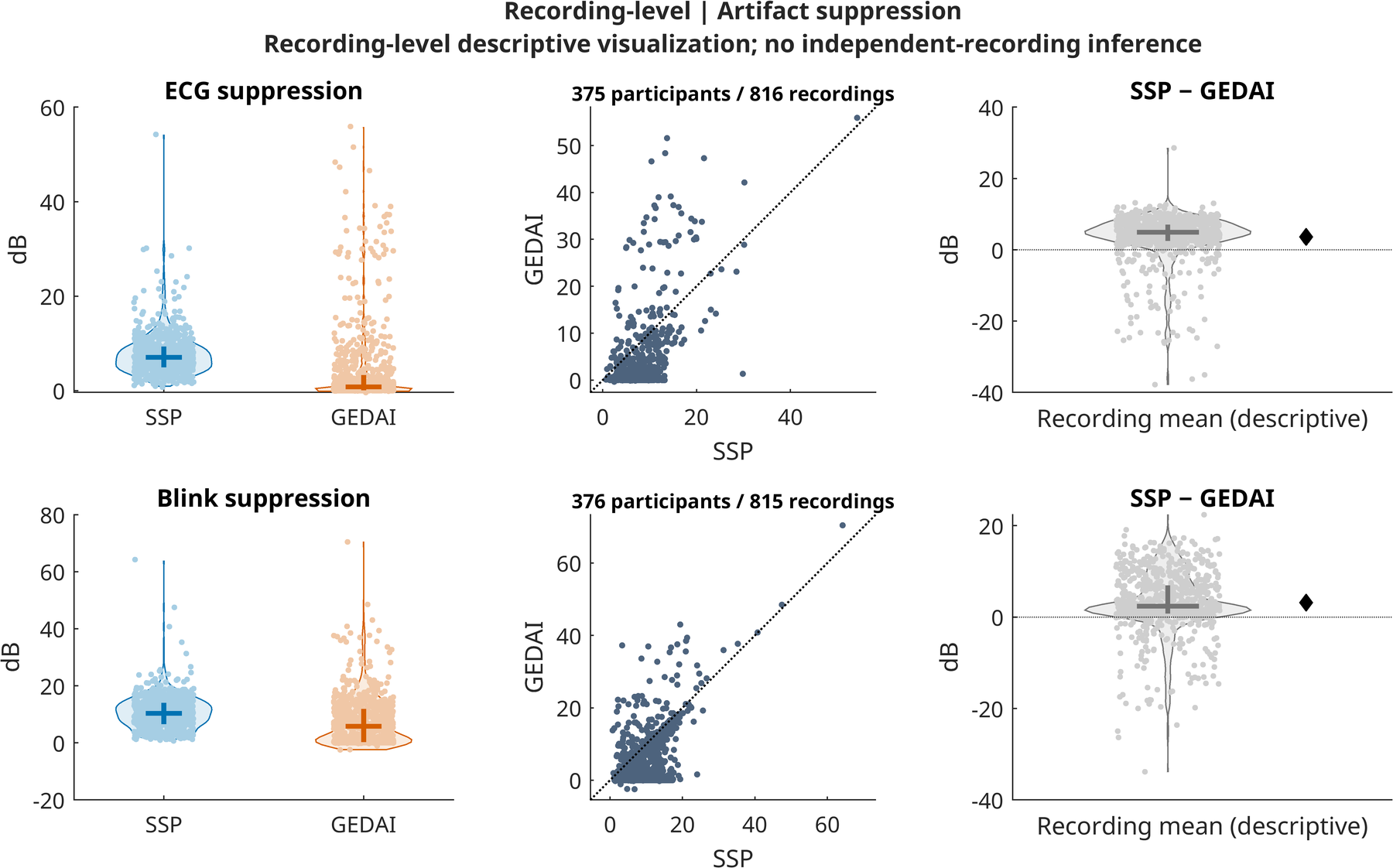

**Figure S2.** Event-locked suppression in individual recordings: cardiac (816 recordings, 375 participants) and blink (815 recordings, 376 participants). Layout as in Figure S1; descriptive only.

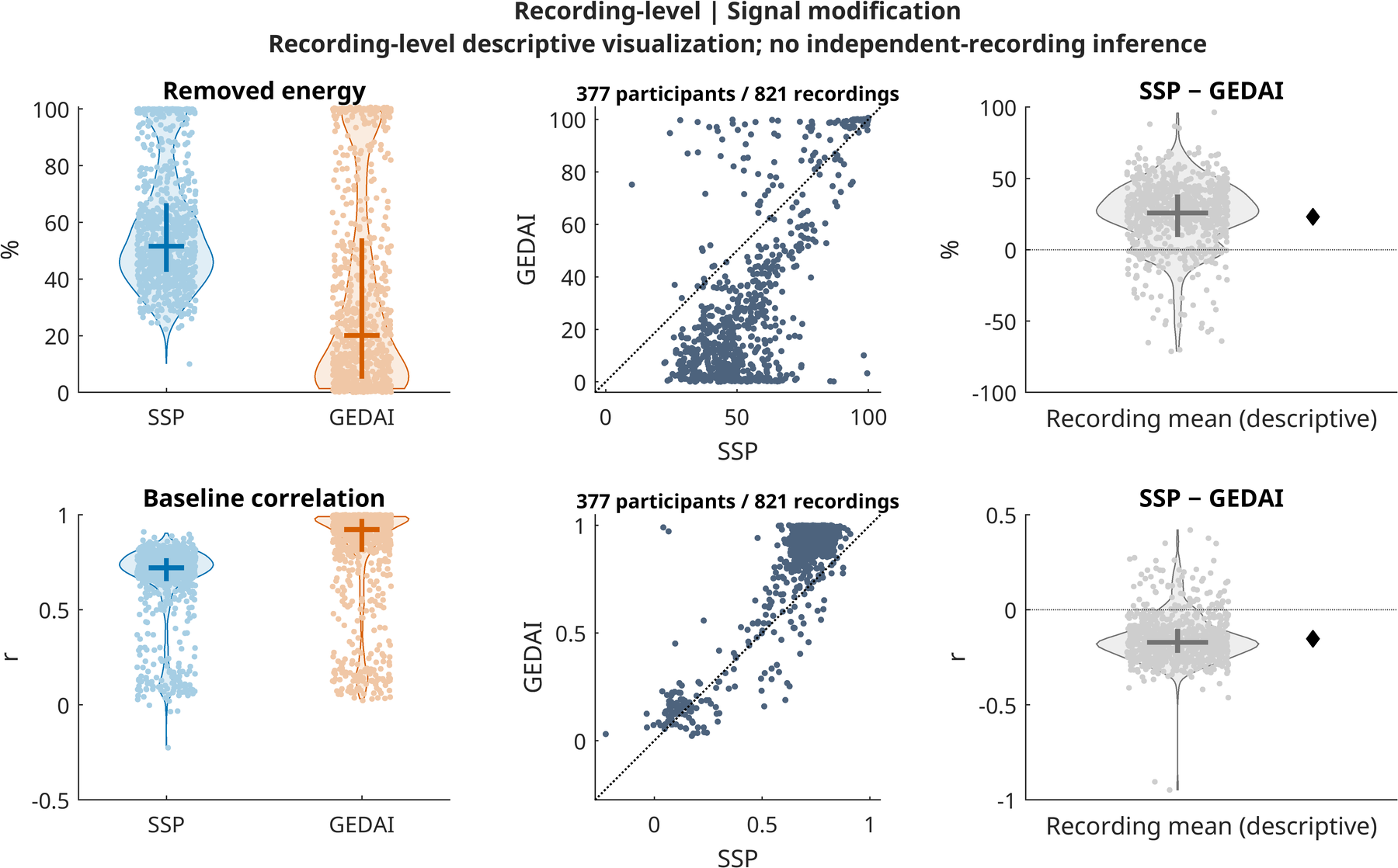

**Figure S3.** Removed-signal energy and correlation with the uncleaned data in individual recordings (821 recordings, 377 participants). Layout as in Figure S1; descriptive only.

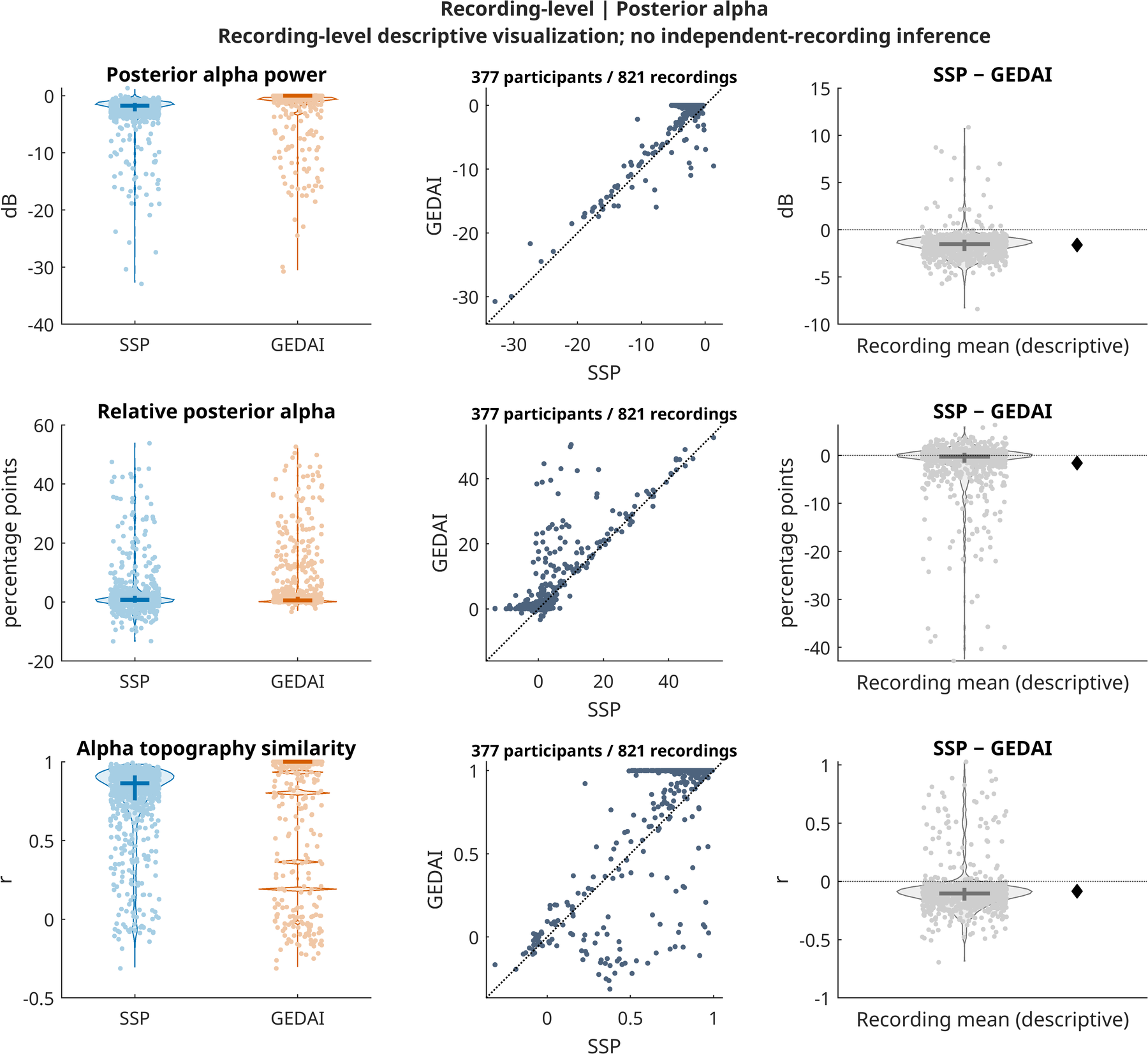

**Figure S4.** Posterior alpha outcomes in individual recordings (821 recordings, 377 participants). Layout as in Figure S1; descriptive only.

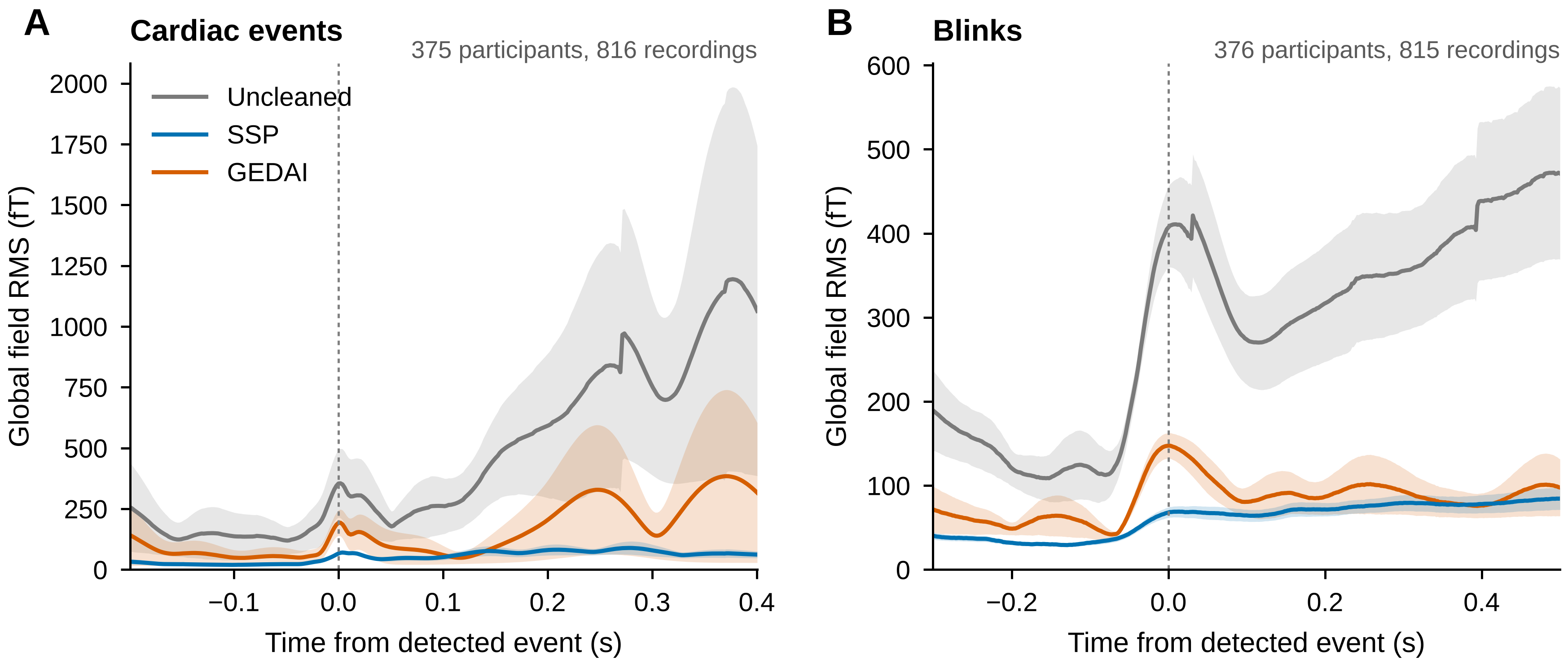

**Figure S5.** Event-locked activity, participant-weighted mean time courses. Global field RMS around (A) cardiac events (375 participants, 816 recordings) and (B) blinks (376 participants, 815 recordings) for the uncleaned data, SSP and GEDAI. Curves show equal-weight participant means and shaded areas ± SE; the dotted vertical line marks the detected event. These means are dominated by a minority of recordings with very large amplitudes, which produce the rising curves, wide bands and abrupt steps late in the epochs. The recording medians and interquartile ranges are shown in Figure 3 of the main text.

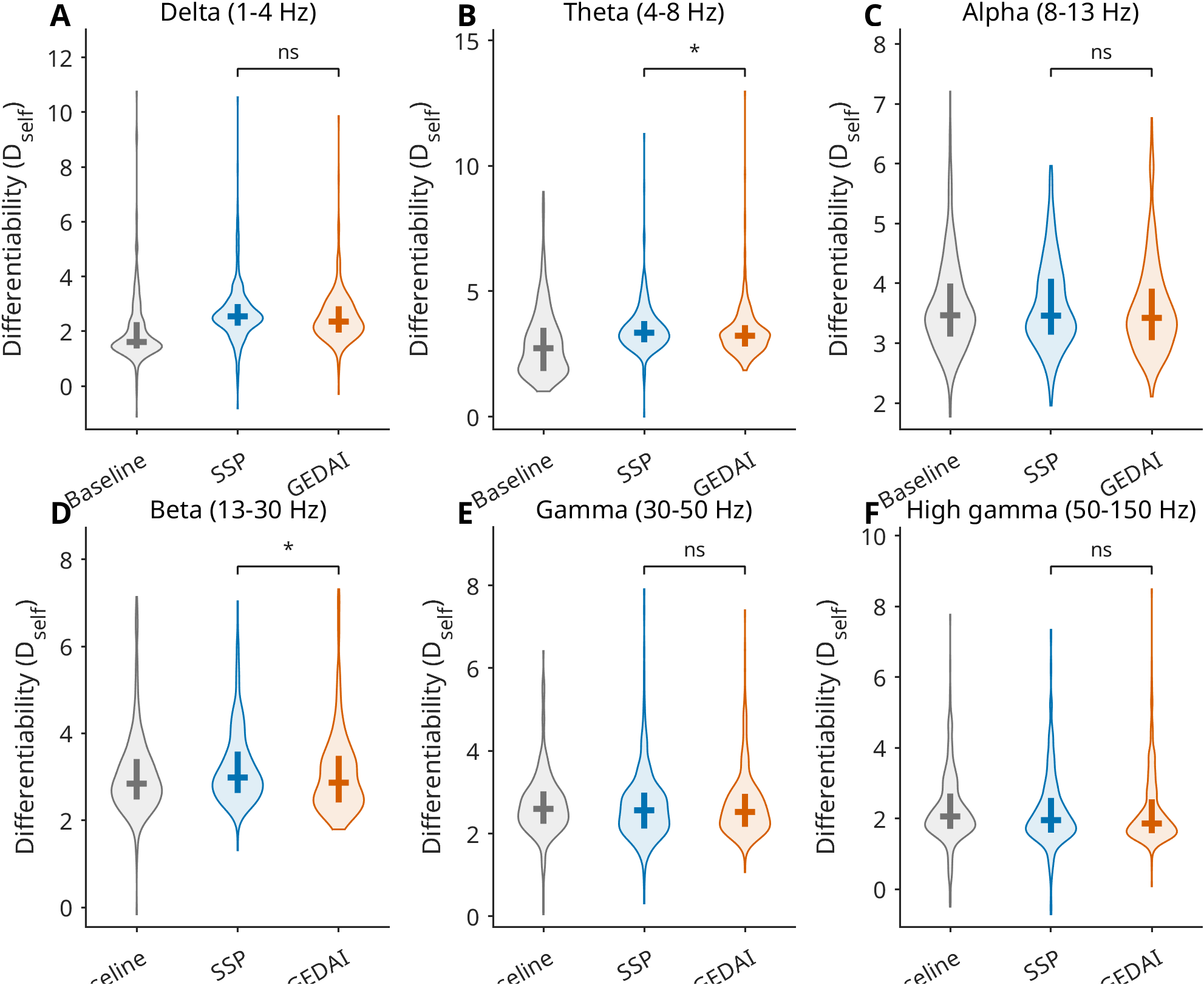

**Figure S6.** Source-level spectral differentiability (D_self_) by frequency band: (A) delta, 1–4 Hz; (B) theta, 4–8 Hz; (C) alpha, 8–13 Hz; (D) beta, 13–30 Hz; (E) gamma, 30–50 Hz; (F) high gamma, 50–150 Hz (777 recordings, 358 participants). Violins show the distribution of participant averages for the uncleaned data, SSP and GEDAI; thick lines show the interquartile range and horizontal ticks the median. Brackets show the SSP − GEDAI comparisons (two-sided Wilcoxon signed-rank tests, Holm-corrected across the six bands); post hoc contrasts with the uncleaned data are given in Supplementary Table S3. ns, p ≥ 0.05; *, p < 0.05.

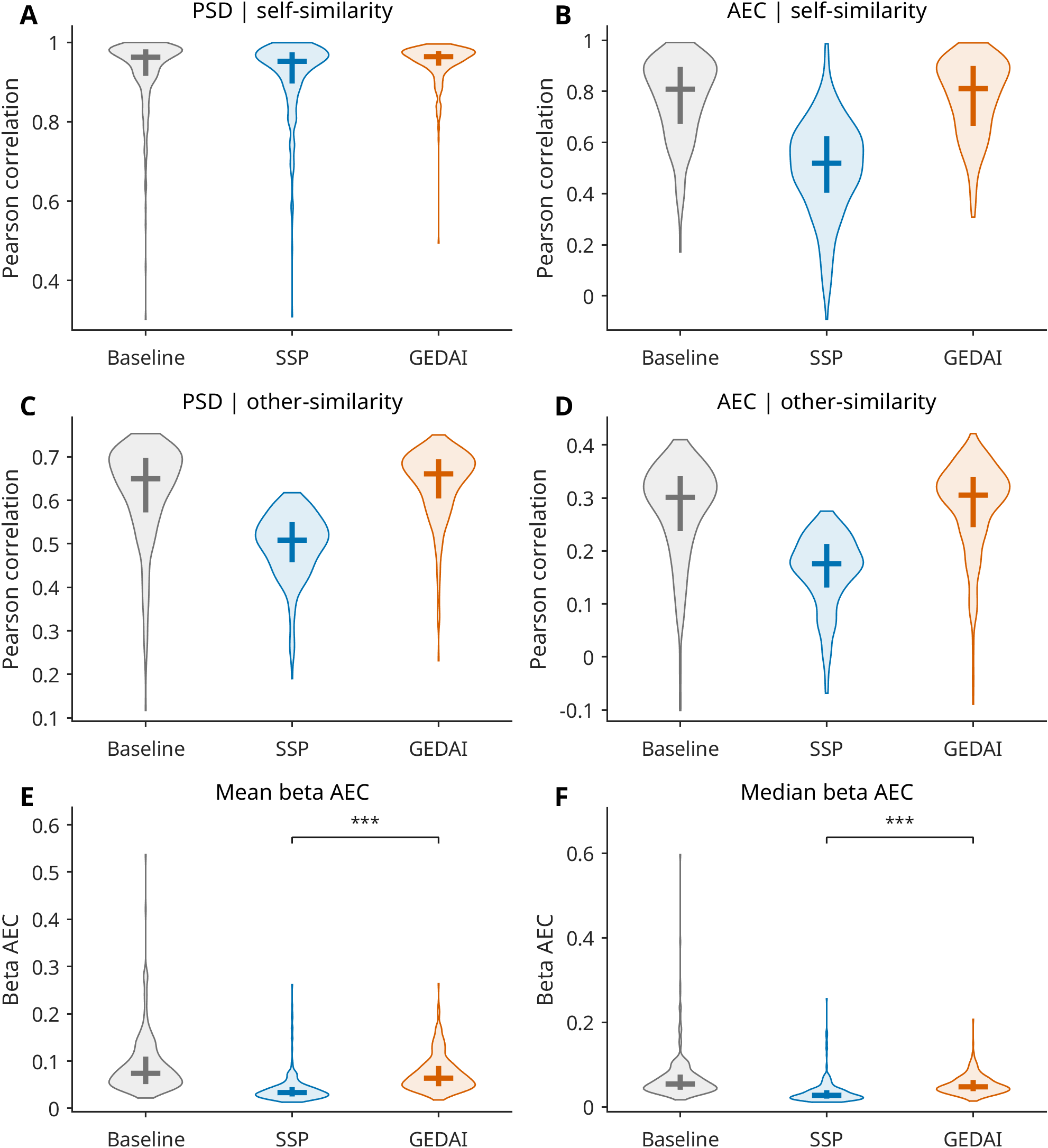

**Figure S7.** Components of source-level fingerprinting and beta AEC strength (777 recordings, 358 participants). (A, B) Self-similarity and (C, D) other-similarity (Pearson correlation between segments) of broadband regional spectra and beta-band AEC; descriptive, not tested. (E, F) Mean and median beta AEC across the 2,278 edges (exploratory); brackets show the SSP − GEDAI comparisons, Holm-corrected across the two strength outcomes, and post hoc contrasts with the uncleaned data are given in Supplementary Table S3. ***, p < 0.001. Conventions as in Figure 7 of the main text.

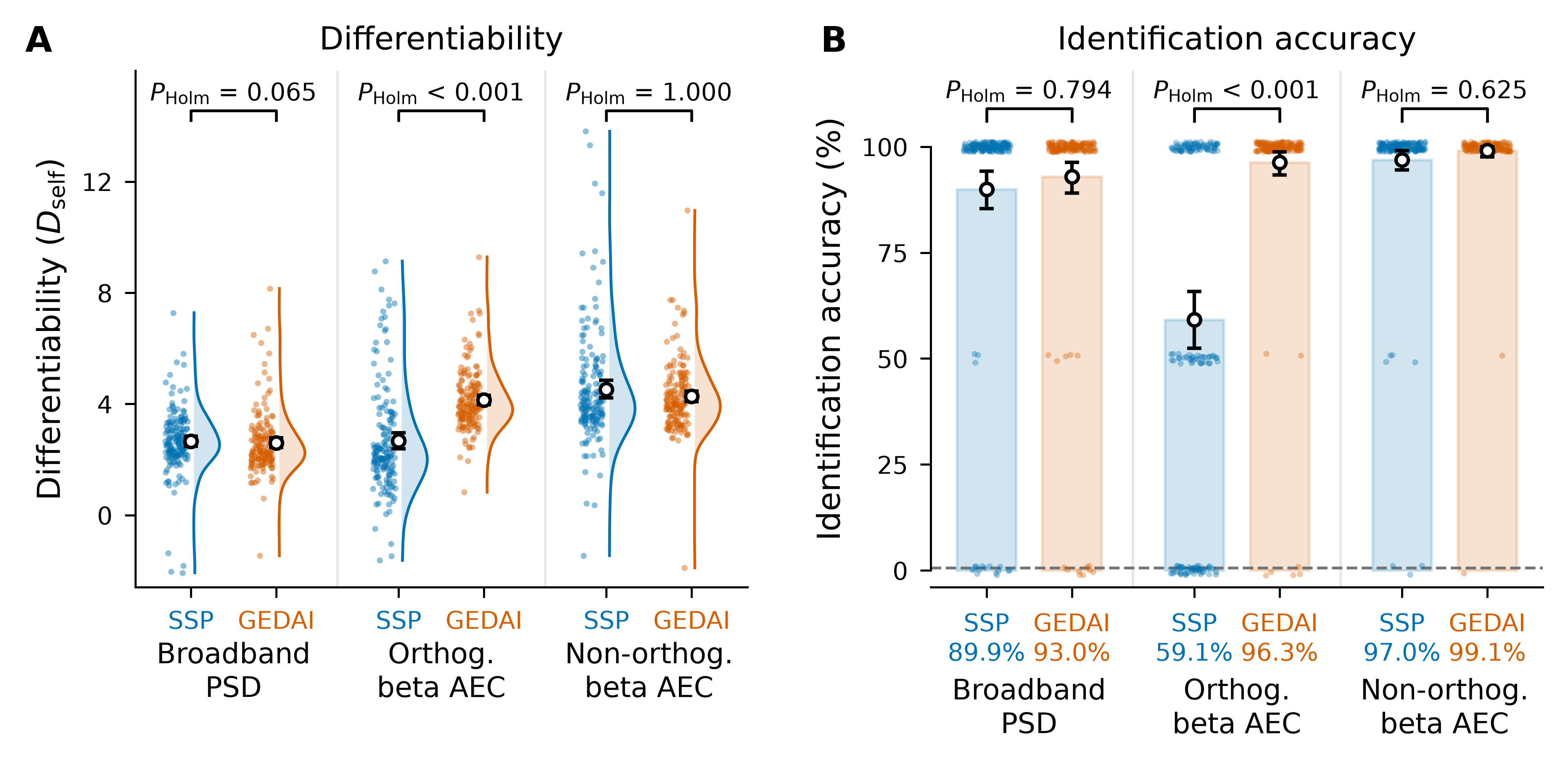

**Figure S8.** Within-recording fingerprinting in the independent WAND cohort after SSP and GEDAI (164 participants). (A) Participant-level differentiability (D_self_) of broadband PSD and of orthogonalized and non-orthogonalized beta AEC: dots are participants and half-violins show their distribution. (B) Bidirectional identification accuracy: dots are participant-level accuracies (0%, 50% or 100% for zero, one or two correct matches; jittered), bars show group means, and means are listed below each method. In both panels, open circles and whiskers mark means with percentile 95% bootstrap confidence intervals (20,000 participant resamples). The dashed line in B marks chance (1/164, 0.61%). Brackets show Holm-adjusted paired Wilcoxon comparisons between SSP and GEDAI for each fingerprint. SSP is shown in blue and GEDAI in orange, as in the main text.

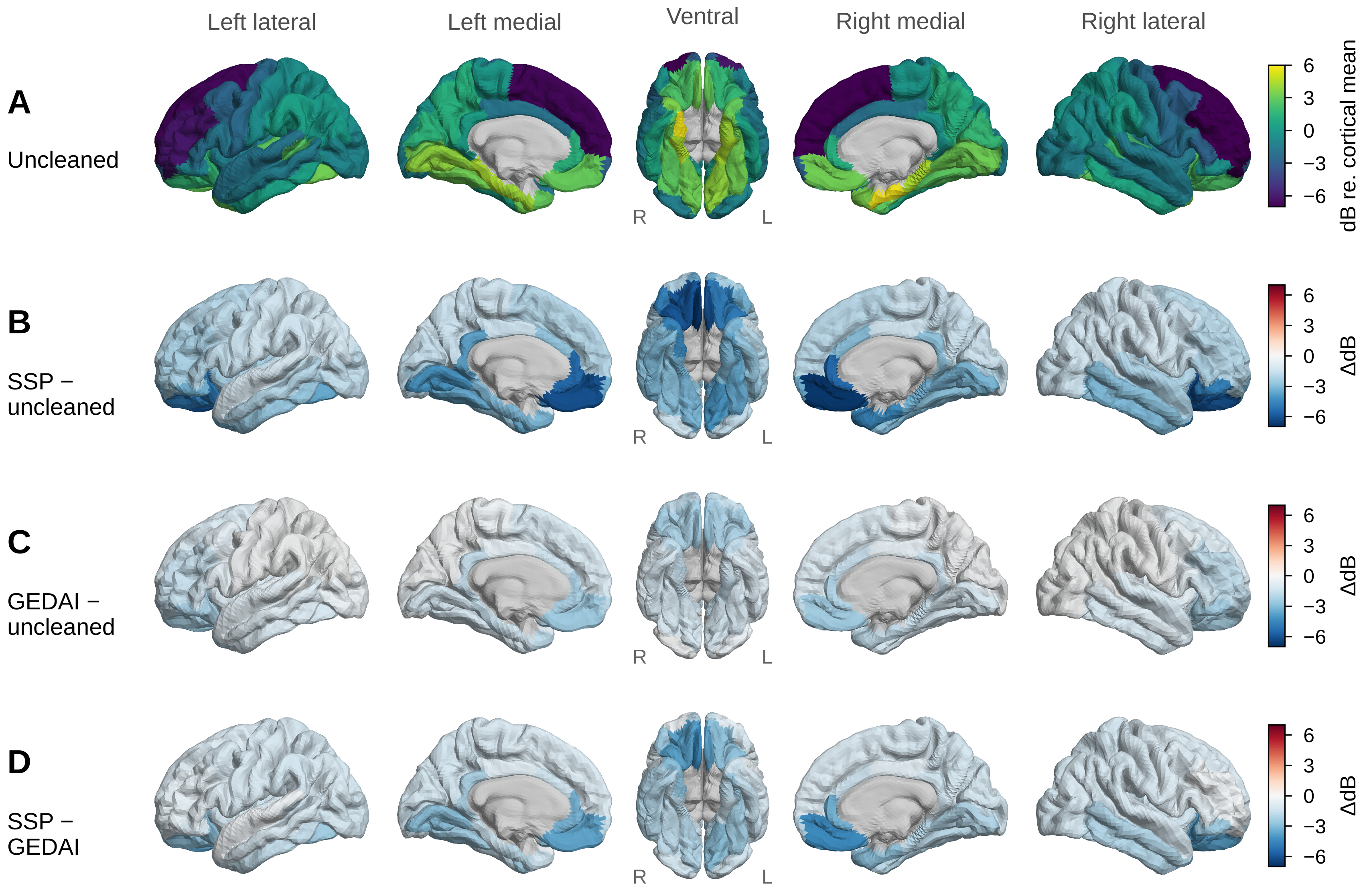

**Figure S9.** Cortical distribution of source-space alpha power (777 recordings, 358 participants). (A) Alpha (8–13 Hz) power of each Desikan–Killiany parcel in the uncleaned data, in dB relative to the mean across parcels and participants. (B) SSP − uncleaned and (C) GEDAI − uncleaned paired differences in alpha power (dB; participant means of recording-level log differences). (D) SSP − GEDAI difference (descriptive). Parcels whose paired difference did not reach Benjamini–Hochberg q < 0.05 across the 68 parcels (paired t tests; post hoc) are shown faded (17 parcels for GEDAI, none for SSP). Views as in Figure 8 of the main text.
